# Ignoring hemispheric homology miscalibrates parcel-level null models and cross-validation of brain maps: a simulation study and reanalysis

**DOI:** 10.64898/2026.11.30.770177

**Authors:** Yavuz Selim İşler

## Abstract

**Background:** Brain maps are compared region by region with two tools: spin tests, which assess the correlation between two maps against randomly rotated copies of one map, and prediction models, which are assessed on held-out regions (cross-validation). Both treat regions as observations, yet a region and its homologue in the other hemisphere are near-duplicates. We examined whether ignoring this hemispheric homology distorts both tools, using simulated maps unrelated to the predictors, so that every significant result is a false positive, simulated maps with a known signal, and 12 ENIGMA disorder maps of cortical thickness.

**Results:** Real maps were nearly symmetric, but the rotated maps of common spin tests were not, because the two spheres of the standard template are not mirror images. With 68 regions, the conventional spin on this template declared 9% of correlations between unrelated maps significant, against 6% for a symmetric spin, which moves homologous regions together; 5% is expected. Multivariate analyses were affected more. A regression of an unrelated simulated map on 28 predictors, fitted to all regions and tested against null maps, was significant for 51% of maps with the conventional spin and 8% with the symmetric spin. With the conventional spin and random cross-validation folds, which train the model on homologues of the test regions, 39% of maps appeared predictable; when bilateral blocks of cortex were held out, 3–4% did. In the ENIGMA data, a regression on receptor maps fitted to all regions was significant for 10 of 12 maps with the conventional spin and for 1 with the symmetric spin. The remedies were incomplete with 360 regions, and bilateral blocks reduced the power of ridge regression for strong signals.

**Conclusions:** Null models for brain maps should keep their bilateral structure, and cross-validation should keep a region and its homologue on the same side of every split and hold out spatial blocks. In real data, the conclusions of an analysis depended on these choices. The reanalysis alone cannot show which protocol is correct; in the simulations, the protocols that respect homology came closest to the nominal error rate.

## 1. Background

Comparing brain maps has become a mainstay of human neuroscience. Maps of disease-related cortical change are routinely related to normative maps of receptor density, gene expression, connectivity, cytoarchitecture and neural dynamics to generate mechanistic hypotheses [1–5]. Consortium summary statistics, such as the case–control effect-size maps of the Enhancing Neuro Imaging Genetics through Meta-Analysis (ENIGMA) working groups [6], and open toolboxes that pair them with annotations in common parcellations [7, 8] have made these analyses routine, and recent guidance has begun to catalogue their pitfalls [9]. The unit of observation is the cortical region, and two statistical tools dominate: spatial permutation (“spin”) tests of map-to-map correlations [10, 11] and, increasingly, multivariate prediction models fitted across regions and evaluated by cross-validation [1, 12]. A spin test asks whether two maps are more alike than chance would make them. Their correlation is compared with the correlations obtained after one of the maps has been randomly rotated on a spherical model of the cortex. A prediction model asks whether one map can be predicted from several others, and cross-validation estimates how well it predicts regions that were not used to fit it.

Both tools must cope with the non-independence of regions. Neighbouring regions have similar values, so the effective number of observations is far below the number of regions and parametric tests are liberal [10, 13, 14]. Spin tests address this by randomly rotating the cortical sphere, which preserves spatial autocorrelation [10, 11]; generative alternatives match a map’s variogram [15] or rotate geometric eigenmodes [16]. Comparisons of these null models have documented residual miscalibration arising from the medial wall, heterogeneous parcels and spherical projection [13, 17]. For cross-validation, leakage between training and test data is a recognized cause of irreproducible machine-learning results [18, 19]. In ecology, spatially blocked cross-validation has been promoted to limit leakage along spatial gradients [20–22], with the caveat that blocking can be pessimistic [23]. In brain mapping, a distance-dependent scheme that trains on the regions nearest to a source region and tests on the most distant ones serves the same purpose [1, 12, 24].

Spatial autocorrelation is defined by proximity [9], but brain maps have a second form of dependence that distance does not capture: hemispheric homology. A region and its contralateral homologue share developmental, genetic and connectional properties, and most of the maps analysed here are highly symmetric (Fig. 1a); in some consortium releases the two hemispheres are identical by construction [25–27]. Homologues are therefore near-duplicate observations located in opposite hemispheres. In statistical terms this is grouped dependence, and the general remedy is known: observations that depend on one another must be kept together when the data are split [20]. What has not been examined is this particular grouping in brain maps: whether cross-validation schemes respect it, whether null models keep it, and how the two interact. Homology creates a leakage channel that neither random nor conventional spatially blocked cross-validation closes, and it places a specific demand on spin tests: null maps must be as bilaterally symmetric as real ones. Spin implementations aim for this by applying the mirror image of the left-hemisphere rotation to the right hemisphere [10, 11] — an operation that preserves symmetry only if the two hemispheres’ spherical coordinate frames are themselves mirror images. In a widely used implementation, generative null models are produced for each hemisphere separately [8], which can discard bilateral structure altogether.

**Fig. 1.**
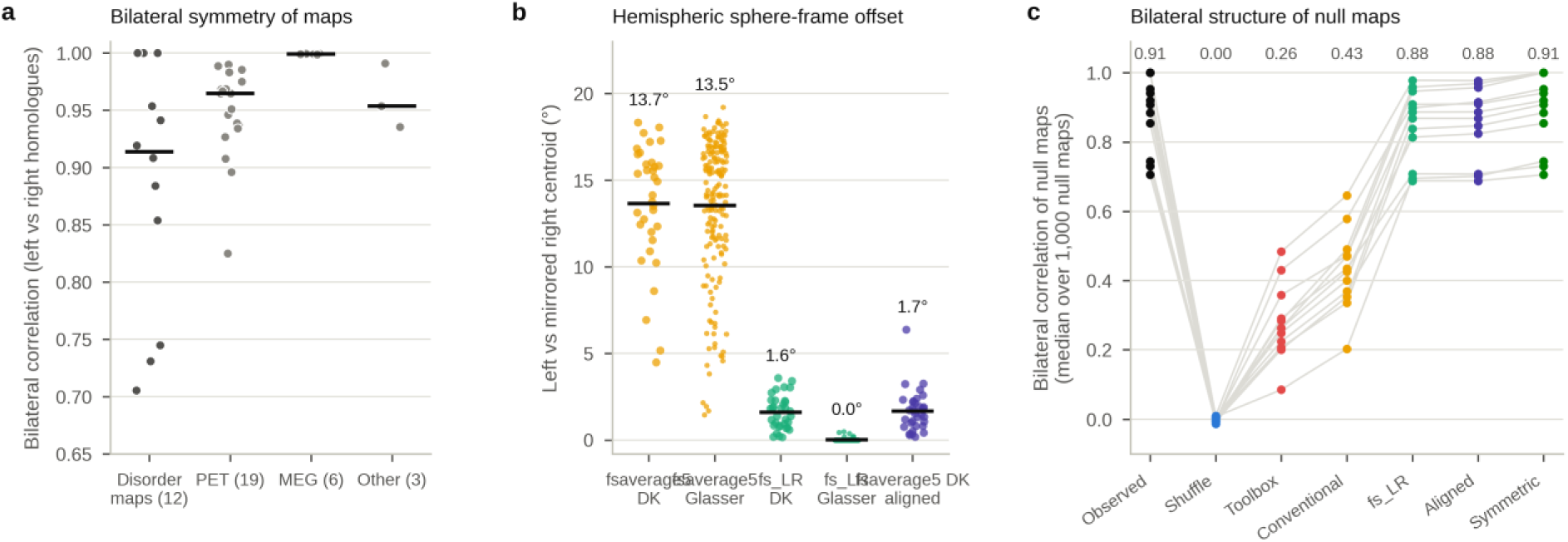
Brain maps are nearly symmetric between hemispheres, but common spin tests lose this symmetry. **a**, Correlation between left-hemisphere values and the values of the right-hemisphere homologues, for the 12 disorder maps and the 28 annotations (19 positron emission tomography (PET) maps, 6 magnetoencephalography (MEG) maps and 3 other maps). Each dot is one map; bars are medians. **b**, Angle on the sphere between each left-hemisphere parcel centroid and the mirror image of its right homologue, for the Desikan–Killiany (DK) and Glasser parcellations on the fsaverage5 and fs_LR spheres, and for fsaverage5 after one rigid rotation of the right frame (aligned). Each dot is one homologous pair; bars and numbers are means. **c**, Bilateral correlation of null maps. Lines follow the 12 disorder maps from the observed value to the median over 1,000 null maps of each null model (Table 2); numbers are medians across maps.

Here we ask whether ignoring hemispheric homology is a source of error for both tools, and we address three questions. First, do common null models keep the bilateral symmetry of brain maps, and do tests of map-to-map correlation remain valid when they do not? Second, do homologous regions leak across cross-validation folds, and which combinations of cross-validation scheme and null model give valid tests of prediction? Multivariate models are also tested without cross-validation, by a spin test of the in-sample fit [1], and we examine that test as well. Third, how much do these choices change the conclusions of an analysis of real data? We answer the first two questions with simulated maps for which the truth is known, on parcellations of 68 and 360 regions. We answer the third with a reanalysis of 12 ENIGMA maps of cortical thickness and 28 annotations. The study is limited to parcel-level analyses. Part of it was specified in an analysis plan before the analyses were run, and we distinguish these analyses from those added later.

## 2. Methods

### 2.1 Study overview

The study has two parts, one for each tool that is used to relate brain maps (Table 1). Part 1 concerns tests of the correlation between two maps. Part 2 concerns tests of whether a map can be predicted from other maps. In both parts we first simulated maps for which the null hypothesis is true by construction, applied every procedure to them and counted how often the null hypothesis was rejected. For a valid test at the 5% level, this false-positive rate should be close to 5%. We then applied the same procedures to public data. The simulations are reported in the structure recommended for simulation studies [28]. The Supplementary Methods, Notes and Figures are in Additional file 1, the Supplementary Tables in Supplementary Data 1 (Additional file 2) and the completed reporting checklists in Supplementary Data 2 (Additional file 3).

**Table 1.** Overview of the study design.

|  | **Part 1: tests of map-to-map correlation** | **Part 2: tests of prediction (cross-validated and in-sample)** |
|---|---|---|
| Question | Do null models keep the bilateral symmetry of brain maps, and are tests calibrated when they do not? | Do homologous regions leak across folds, and which combinations of cross-validation scheme and null model give valid tests? |
| Simulated maps | Zero-mean Gaussian random fields on the 68 Desikan–Killiany regions, independent of the annotations by construction. Within each hemisphere the correlation between regions decays exponentially with geodesic distance (correlation length 77 mm, calibrated to the disorder maps). Each right-hemisphere region is coupled to its left homologue (bilateral coupling 0.9). | 500 further maps from the same generator with the same settings (not the Part 1 maps) |
| Null hypothesis tested | The map is unrelated to the annotation | The map cannot be predicted from the 28 annotations |
| Test statistic | Pearson correlation between the map and each of the 28 annotations; two-sided | Cross-validated R<sup>2</sup> of ridge regression and of k-nearest-neighbour regression (mean test-set correlation for the distance-dependent splits); one-sided |
| Procedures compared | Six permutation null models and two generative null models (Table 2) | Seven cross-validation schemes (Table 3), each tested with five permutation null models (all except the toolbox spin; all six in the ENIGMA data); a least-squares fit to all regions (in-sample test), tested with the same five null models and the toolbox spin |
| Performance measure | False-positive rate: the share of true null hypotheses rejected at the 5% level. Rates between 2.5% and 7.5% are treated as acceptable. | False-positive rate, as in Part 1; spurious performance (mean cross-validated R<sup>2</sup> of signal-free maps); power for maps with an added signal |
| Repetitions | 1,000 simulated maps; 1,000 null maps per test (generative null models: the first 500 maps; 500 null maps per test) | 500 simulated maps without signal and 150 with signal at each signal share; 500 null maps per test |
| Monte Carlo error | About 0.7 percentage points for a 5% rate if each map gave one test; the reported rates pool the 28 tests per map and are more precise | About 1 percentage point for a 5% rate (500 maps); larger for power (150 maps) and for the analyses with 200 or 300 maps |
| Sensitivity analyses | Correlation length 25–100 mm; bilateral coupling 0–1; approximate hemispheric correspondence; 360-region parcellation | Correlation length 50 mm; approximate correspondence (200 maps); 360-region parcellation (300 maps); one value per homologous pair |
| Empirical analysis | 336 correlations between 12 ENIGMA disorder maps and 28 annotations; 10,000 null maps per test (for the P value that the toolbox returns, the first 1,000, the toolbox's default number of rotations) | Prediction of the same 12 disorder maps from the 28 annotations; 2,000 null maps per test |

**Table 2.**
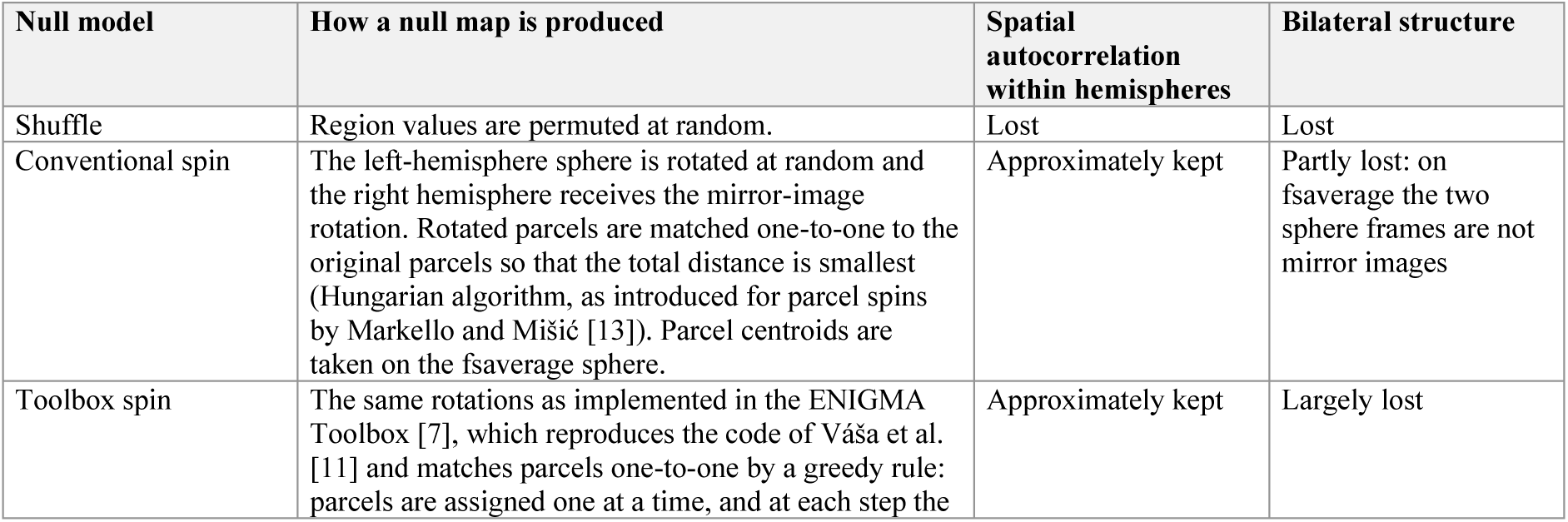
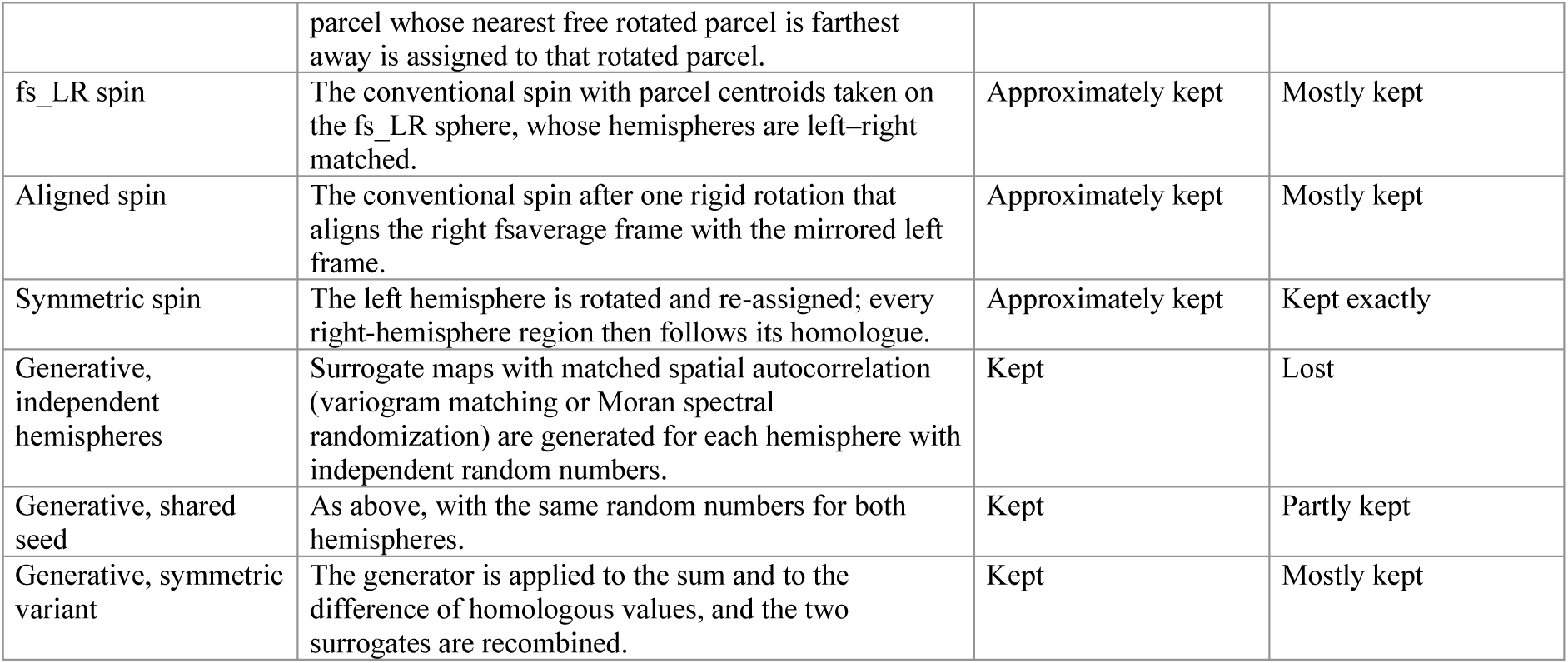
Null models compared.

### 2.2 Empirical maps

The maps to be explained, which we call targets, were twelve case–control maps of cortical thickness from ENIGMA working groups [25–27, 29–37], distributed with the ENIGMA Toolbox [7]. Each map gives the standardized mean difference between cases and controls (Cohen’s d) in the 68 cortical regions of the Desikan–Killiany atlas [38]. One map per disorder was selected by a fixed rule; Supplementary Table 1 lists the twelve disorders. For three of them (attention-deficit/hyperactivity disorder, autism spectrum disorder and conduct disorder) the released effects are averages of the two hemispheres, so their left and right values are identical.

The maps used to explain the targets, which we call annotations, were 28 region-level maps from cohorts independent of the ENIGMA samples. They comprise 19 positron emission tomography (PET) maps of receptor and transporter densities [1] and magnetoencephalography (MEG) power in six frequency bands [39–41]. The other three are the weighted degree of the group-average structural and functional connectomes [7] and Mesulam’s classes of laminar differentiation [42]. All annotations are defined on the same 68 regions; the PET maps use the coarsest scale of the Lausanne parcellation, whose cortical regions correspond one-to-one to the Desikan–Killiany regions [43].

### 2.3 Parcellation, homologous regions and sphere frames

Hemispheric homology enters the analysis through pairs of regions. The Desikan–Killiany atlas has 34 regions in each hemisphere, and every region has one homologue, the region with the same label in the other hemisphere. We call the similarity between the values of homologous regions the bilateral structure of a map and summarize it by its bilateral correlation: the Pearson correlation between the 34 left-hemisphere values and the values of their right-hemisphere homologues. To test whether the findings depend on the parcellation, part of the simulations of signal-free maps was repeated on the Glasser parcellation [44], which has 180 homologous pairs (Supplementary Methods).

Spin tests represent each region by the centroid of its vertices on a sphere (Section 2.6). When the left hemisphere is rotated, the right hemisphere receives the mirror-image rotation, which keeps homologues together only if the two spheres are mirror images of each other. We measured the departure from this condition as the angle between each left-hemisphere centroid and the mirror image (x → −x) of the centroid of its right homologue. The angle was computed on the FreeSurfer fsaverage5 sphere [45], which the ENIGMA Toolbox uses, and on the fs_LR sphere, on which the two hemispheres were constructed to correspond [46]. We also estimated the single rigid rotation of the right-hemisphere centroids that brings them closest to the mirrored left-hemisphere centroids (Kabsch algorithm).

### 2.4 Simulated maps

A false-positive rate can be measured only on maps for which the null hypothesis is known to be true. We therefore simulated target maps that have the two kinds of dependence found in real maps, similarity between neighbouring regions and similarity between homologues, but are generated independently of the annotations. Each was a zero-mean Gaussian random field on the 68 regions, standardized across regions. We call these maps signal-free.

Within the left hemisphere, the correlation between two regions was exp(−d/λ), where d is the geodesic distance between them along the cortical surface (Supplementary Methods) and λ is the correlation length. The hemispheres were coupled through homologous pairs. The right-hemisphere field was ρ times the left-hemisphere field at the homologous regions plus √(1 − ρ²) times an independent field with correlation exp(−d/λ) over right-hemisphere distances, where ρ is the bilateral coupling. The correlation between two right-hemisphere regions therefore equals exp(−d/λ) only where the distances between homologous pairs agree in the two hemispheres. At ρ = 0 the hemispheres are independent, and at ρ = 1 they are identical.

Both parameters were set from the disorder maps. The correlation length was calibrated by simulation, because a direct estimate from maps with 34 regions per hemisphere is biased downwards. The generating value at which simulated maps gave the same direct estimate as the real maps was 77 mm (Supplementary Methods; Supplementary Fig. 1). The bilateral coupling was set to 0.9, close to the median bilateral correlation of the disorder maps (0.91).

To measure power, we also simulated maps that carry a known signal: y = √s · z(Xβ) + √(1 − s) · e. Here X contains three annotations drawn at random from the 28, and β holds three independent standard normal coefficients. The function z(·) standardizes its argument across regions, and e is a signal-free map generated as above. The signal share s is the proportion of the variance of the map that comes from the annotations; we used 0.1, 0.3 and 0.5.

### 2.5 Null hypotheses tested

The two parts test different null hypotheses. In Part 1 the null hypothesis is that a target map is unrelated to an annotation. The test statistic is the Pearson correlation between the two maps across regions, and the test is two-sided, so absolute values are compared.

Part 2 requires a statement of what cross-validated performance is meant to estimate, because all 68 regions are observed and there are no unseen regions to predict. We take this estimand to be the performance of a model fitted to the whole map on an independent replicate of that map, with the same signal and new noise. Under this definition a signal-free map has nothing that can be predicted, and any positive performance is spurious. If the aim is instead to interpolate between the observed regions of one map, similarity between neighbours and between homologues is legitimate information. Our verdicts on cross-validation schemes refer to prediction of an independent replicate, not to interpolation.

In Part 2 the null hypothesis is that a target map cannot be predicted from the 28 annotations. The test statistic is the cross-validated performance of a prediction model (Section 2.6), and the test is one-sided, because only performance above chance is evidence of prediction. In both parts the P value was computed from N null maps (Section 2.6) as P = (1 + b)/(1 + N) [47]. Here b is the number of null maps whose statistic is at least as extreme as the observed one. The complete analysis, including any tuning of the model, was repeated for every null map.

### 2.6 Procedures compared

#### Null models

A null model turns the target map into surrogate maps, called null maps, that should keep the dependence structure of the map but not its relation to the annotations. We compared six null models that permute the values of the target map among regions (Table 2). Shuffling permutes them at random [48]. The other five are spin tests [10, 11]: the region centroids are rotated on the sphere, each rotated centroid is matched one-to-one to an original centroid, and the values move with the match. In every spin except the toolbox spin, the match minimizes the total distance between rotated and original centroids (Hungarian algorithm), a variant introduced by Markello and Mišić [13]. The toolbox spin uses the greedy rule of Váša et al. [11], whose code the ENIGMA Toolbox reproduces; our implementation reproduced the permutations and P values of the toolbox exactly (Supplementary Note 1). Two differences between the spins matter for what follows. The aligned spin is the conventional spin applied after the right sphere frame has been aligned (Section 2.3), so the comparison of the two shows the effect of frame misalignment. The symmetric spin moves each homologous pair as a unit and therefore keeps the bilateral correlation of a map exactly.

Generative null models do not permute values; they simulate new maps with the spatial autocorrelation of the target map. We evaluated two, variogram matching [15] and Moran spectral randomization [49, 50], with the settings that the neuromaps package uses for surface data [8], in which each hemisphere is generated separately. We compared three ways of treating the hemispheres (Table 2). The two hemispheres received independent random numbers, or the same random numbers, or were generated by a symmetric variant, in which the generator is applied to the sum and to the difference of homologous values (Supplementary Methods). For variogram matching we also generated both hemispheres at once, from Euclidean distances between region centroids.

#### Prediction models

In Part 2 a model predicts the value of the target map in a region from the values of the 28 annotations in that region, so the regions are the observations. We used two models. Ridge regression [51] is a linear model whose coefficients are shrunk towards zero by a penalty, which limits overfitting when there are many predictors relative to observations (here 28 and 68). The second model, k-nearest-neighbour (kNN) regression, predicts a region as the mean of the five training regions whose annotation values are closest to its own. It is a flexible, non-linear model, which the analysis plan predicted would gain more from leakage (Section 2.9).

#### Cross-validation schemes

Cross-validation divides the regions into a training set, on which the model is fitted, and a test set, on which it is evaluated. We compared seven schemes, which differ in two properties (Table 3 gives their construction). The first is whether a region and its homologue can fall on opposite sides of a split. Four schemes allow this (random folds, spatial blocks, within-hemisphere blocks and the distance-dependent split [1, 24]), and three do not (homologue-pair folds, bilateral spatial blocks and the homologue-aware distance-dependent split). We call the first group leaky schemes and the second group homologue-aware schemes. We quantify this property by homologue leakage, the share of test regions whose homologue is in the training set. The second property is whether the test regions are spatially separated from the training regions, as in the blocked schemes (4–10 regions per block) and the distance-dependent schemes, or interspersed with them.

**Table 3.**
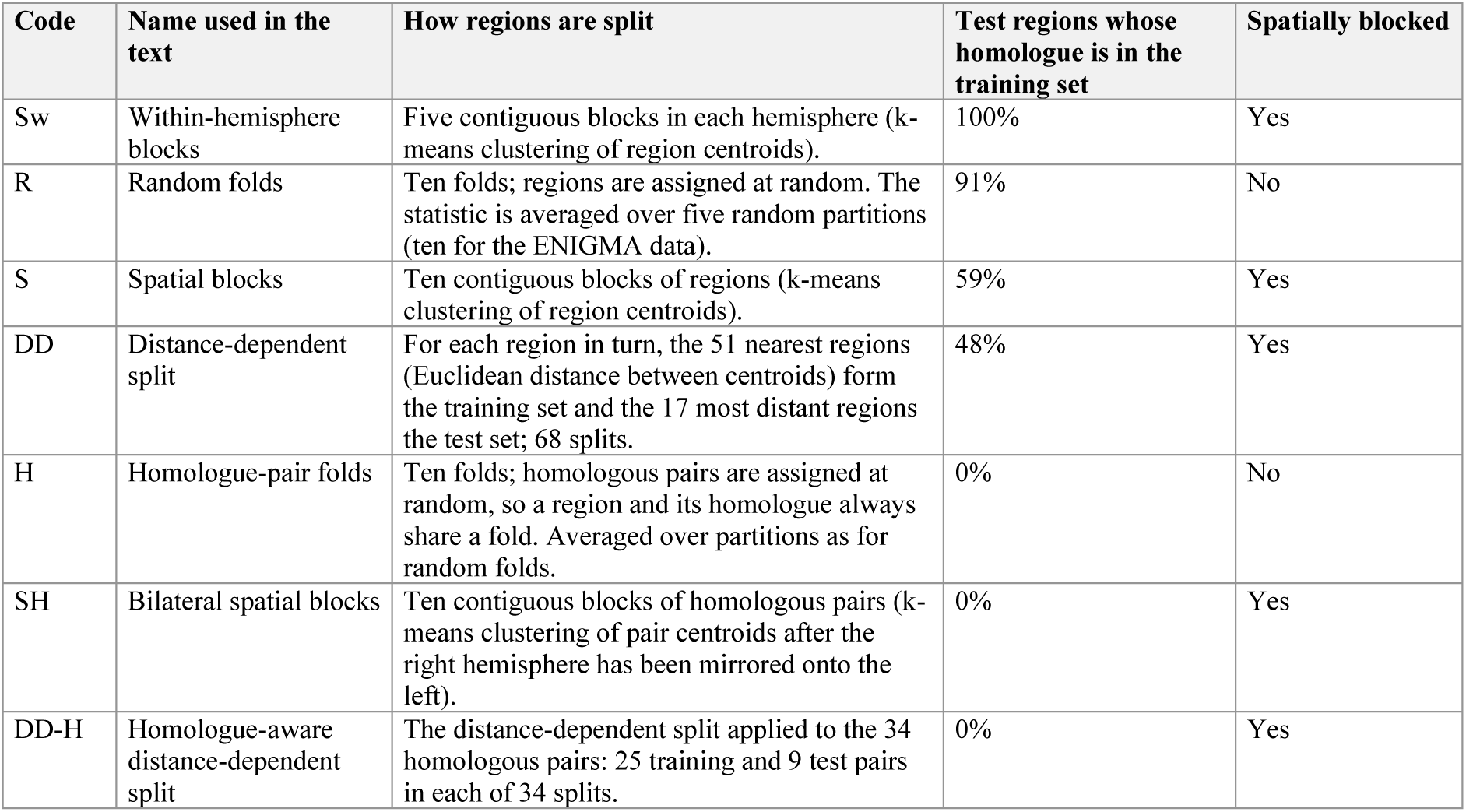
Cross-validation schemes compared.

| **Code** | **Name used in the text** | **How regions are split** | **Test regions whose homologue is in the training set** | **Spatially blocked** |
|---|---|---|---|---|
| Sw | Within-hemisphere blocks | Five contiguous blocks in each hemisphere (k-means clustering of region centroids). | 100% | Yes |
| R | Random folds | Ten folds; regions are assigned at random. The statistic is averaged over five random partitions (ten for the ENIGMA data). | 91% | No |
| S | Spatial blocks | Ten contiguous blocks of regions (k-means clustering of region centroids). | 59% | Yes |
| DD | Distance-dependent split | For each region in turn, the 51 nearest regions (Euclidean distance between centroids) form the training set and the 17 most distant regions the test set; 68 splits. | 48% | Yes |
| H | Homologue-pair folds | Ten folds; homologous pairs are assigned at random, so a region and its homologue always share a fold. Averaged over partitions as for random folds. | 0% | No |
| SH | Bilateral spatial blocks | Ten contiguous blocks of homologous pairs (k-means clustering of pair centroids after the right hemisphere has been mirrored onto the left). | 0% | Yes |
| DD-H | Homologue-aware distance-dependent split | The distance-dependent split applied to the 34 homologous pairs: 25 training and 9 test pairs in each of 34 splits. | 0% | Yes |

#### Tuning

The ridge penalty was chosen separately in every training set, from 25 values between 10⁻² and 10⁴, by a second cross-validation inside the training set. The inner folds mirrored the outer folds: single regions for random folds, homologous pairs for homologue-pair folds, and the remaining outer blocks for spatial, bilateral spatial and within-hemisphere blocks (Supplementary Methods). The inner folds of the two distance-dependent splits were not spatially blocked: single regions for the distance-dependent split, the common default, and homologous pairs for its homologue-aware variant. When the inner folds ignore the grouping of the outer folds, performance under homologue-pair folds and blocked schemes is underestimated (Supplementary Fig. 2).

#### Performance statistic

For the five schemes that partition the regions into folds, performance was summarized by the cross-validated coefficient of determination, R²cv = 1 − SSE/SST. SSE is the sum of the squared errors of the predictions that the regions received when they were in the test set, and SST is the sum of the squared deviations of the observed values from their mean. R²cv is 1 for perfect prediction, 0 for a model that does no better than the overall mean, and negative for a model that does worse. The test sets of the two distance-dependent schemes overlap, so for them the statistic was the Pearson correlation between observed and predicted values in each test set, averaged over all splits [1].

#### In-sample test

Published analyses also test a multivariate model without cross-validation: the model is fitted to all regions, and its R² is compared with the R² obtained when the same model is fitted to each null map [1]. We evaluated this test as well, for least-squares regression on the 28 annotations and on the 19 receptor maps alone, the predictors of the published analysis [1].

### 2.7 Performance measures

The main performance measure is the false-positive rate: the proportion of signal-free simulated maps for which a test rejected the null hypothesis at P < 0.05. Following Bradley [52], we call a rate acceptable when its estimate lies between 2.5% and 7.5%, and liberal when its whole confidence interval lies above 7.5%. This band is a lenient, descriptive criterion, and we give the estimate in every case. The numbers of simulated maps and null maps (Table 1) were chosen so that the Monte Carlo standard error of a 5% rate estimated from 500 maps is about 1 percentage point. It is at most 2.2 points for any rate estimated from 500 or more maps and larger in the analyses with 150 to 300 maps, whose confidence intervals are given in Supplementary Data 1; percentages are given without decimals. Confidence intervals are 95% Wilson intervals [53] in Part 2 and bootstrap intervals over maps in Part 1, where the 28 tests on one map are dependent. The rotations and folds were drawn once and used for all simulated maps, so the intervals describe variation across maps only.

Two further measures describe cross-validated prediction. Spurious performance is the mean R²cv, or the mean test-set correlation, of the signal-free maps; any value above zero is an artefact. Power is the proportion of maps with signal for which the null hypothesis is rejected. We call a combination of cross-validation scheme and null model a protocol. Protocols with different false-positive rates cannot be compared by their power at P < 0.05, because a liberal test rejects more often whether or not a signal is present. We therefore report power at the threshold at which each protocol rejects exactly 5% of the 500 signal-free maps (Supplementary Methods), which we call power at a matched error rate. Power was estimated from 150 maps at each signal share, under six of the seven schemes; spatial blocks were not included. Other measures from the same simulation are reported in Supplementary Fig. 3.

Five sensitivity analyses tested whether the conclusions depend on the simulation settings (Table 1; Supplementary Methods). They varied the correlation length and the bilateral coupling, made the correspondence between hemispheres approximate, used the 360-region Glasser parcellation with simulated annotations, and analysed one value per homologous pair. For the in-sample test, 2,000 further maps were simulated at each of three values of the bilateral coupling (0, 0.5 and 0.9).

### 2.8 Analysis of the ENIGMA data

In Part 1, each of the 12 disorder maps was correlated with each of the 28 annotations, which gives 336 tests, under every null model. The false-discovery rate (FDR) was controlled across the 336 tests with the Benjamini–Hochberg procedure [54]. We call the resulting adjusted P value q, and a correlation with q < 0.05 is called significant. For the toolbox spin we report results with a two-sided P value and with the P value that the toolbox itself returns, which is one-sided in the direction of the observed correlation. We also compared the number of tests with P < 0.05 with its distribution under a joint null model. In this model all 12 disorder maps are permuted with the same permutation, which keeps the dependence among the tests.

In Part 2, each disorder map was predicted from the 28 annotations with both models, under all seven schemes and the six permutation null models. Within each combination of model, scheme and null model, the FDR was controlled across the 12 maps, and a map with q < 0.05 is called significantly predicted. The in-sample test was applied to each disorder map with both sets of predictors and the same null models, and the FDR was controlled across the 12 maps.

Three robustness checks used a wider range of ridge penalties and other numbers of neighbours, random forests [55], and noise added to each disorder map on the scale of its reported standard errors (Supplementary Methods; Supplementary Figs 4 and 5).

### 2.9 Pre-specified and additional analyses

Part of the study was specified in advance. Before any model was fitted to a disorder map, the hypotheses, the procedures and the decision rules were fixed in an analysis plan dated 28 September 2026. The copy archived with the code is an editorial version of that plan in which only descriptive metadata were corrected; its header gives the SHA-256 digest of the original file. The plan was not deposited in a public registry, so its date rests on our own records; we therefore call it pre-specified and not preregistered. It contained five hypotheses (H1–H5) about cross-validated prediction under four schemes (random folds, homologue-pair folds, spatial blocks and bilateral spatial blocks), tested with shuffling and with the conventional and symmetric spins. Everything else was added later (Supplementary Note 2), including all of Part 1 and the generative null models, for which four further hypotheses (H6a–H6d) were written down before the analyses were run. The in-sample test was added last, while the manuscript was being revised; we decided before running it that its results would be reported whatever their direction. The pre-specified simulations also differed from the final ones in three settings: they used a correlation length of 50 mm, a single random partition for random folds and homologue-pair folds instead of the mean over five, and inner folds of single regions. Section 3.8 gives the verdicts, and Supplementary Note 3 reports the pre-specified analyses in their original form.

### 2.10 Software, reproducibility and use of AI tools

Analyses were run in Python 3.11 with fixed random seeds; the package versions are listed in Supplementary Methods. All code, the derived data and every result file are public (see Availability of data and materials), and a single script reruns every analysis and regenerates the result files, figures and supplementary tables. The null models and cross-validation schemes recommended here are implemented in the open-source Python package hemisafe, part of the same archive; the in-sample test and the analysis of one value per homologous pair are in the analysis code. Reporting follows the REFORMS [56] and DOME [57] recommendations; the completed checklists are in Supplementary Data 2.

The idea, the design of the study and its implementation in code are the author’s. Claude (Anthropic) was used for code corrections, the grouping of the figures and editorial support. The author checked all results and takes full responsibility for the content of the article.

## 3. Results

### 3.1 Brain maps are nearly symmetric between hemispheres, and common spin tests do not keep this symmetry

We first measured how similar the two hemispheres of each map are. In the 12 disorder maps, the bilateral correlation had a median of 0.91 and was at least 0.71 in every map. In three maps the hemispheres were identical, because hemisphere-averaged effects had been released (Fig. 1a). The 28 annotations were more symmetric still (median 0.97). In a region-level analysis, every region thus has similar neighbours and, in addition, a near-copy in the other hemisphere.

A spin test can keep this symmetry only if the two spheres on which the regions are rotated are mirror images of each other. On the fsaverage5 sphere they are not. The centroids of homologous regions deviated from mirror symmetry by 14° on average, for the Desikan–Killiany and for the Glasser parcellation alike (Fig. 1b). On the fs_LR sphere the mean deviation was 2° or less, and a single rigid rotation of the right fsaverage5 frame by 17° reduced the mean to 2°. The offset is thus a property of the fsaverage coordinate frames and not of the parcellation.

This offset changes the null maps. The conventional spin applies the mirror image of the left-hemisphere rotation to the right hemisphere, so on fsaverage it sends homologous regions to different places. Across the disorder maps, the median bilateral correlation was 0.91 in the observed maps. It fell to 0.43 in the null maps of the conventional spin and to 0.26 in those of the toolbox spin (Fig. 1c). The fs_LR and aligned spins kept most of it (0.88), the symmetric spin kept it exactly, and shuffling removed it.

### 3.2 Null models that lose bilateral structure give too many false positives in tests of map-to-map correlation

To test whether the loss of symmetry matters, we correlated simulated maps that were generated independently of the annotations with each of the 28 annotations, and counted rejections at the 5% level (Fig. 2a). Shuffling rejected 28% of these true null hypotheses, as expected for a null model that ignores spatial structure. The toolbox spin rejected 12% and the conventional spin 9%. The fs_LR, aligned and symmetric spins rejected 6–7%, which is still above 5% but within the band that we call acceptable.

**Fig. 2.**
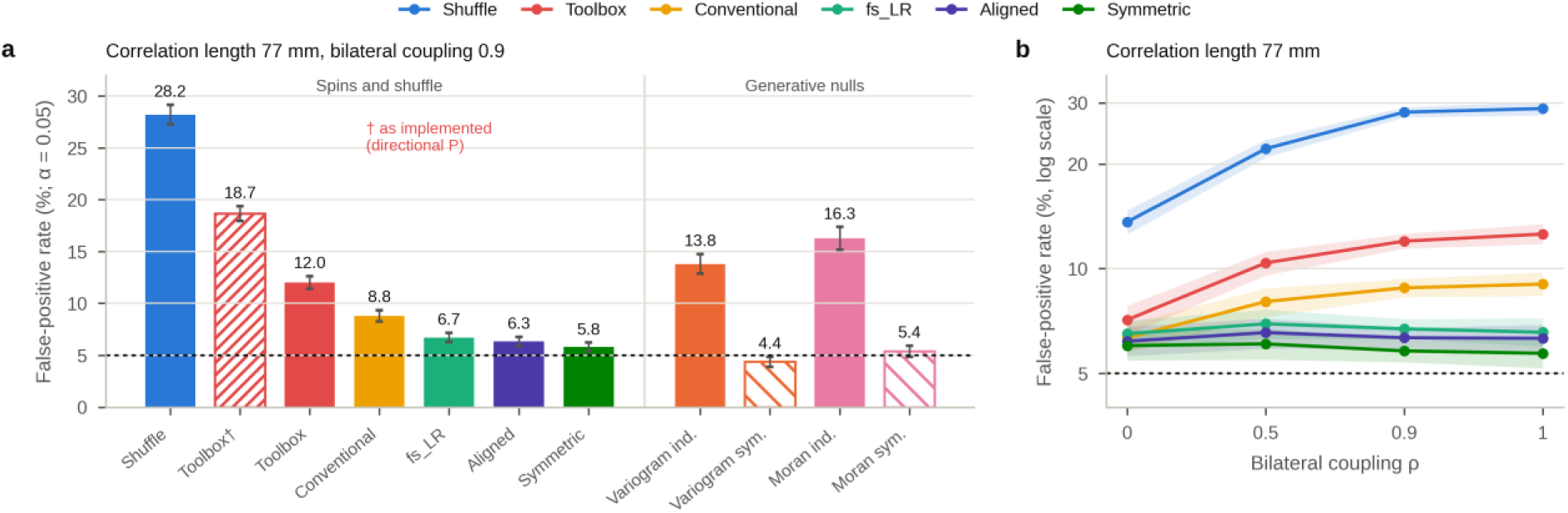
Null models that lose bilateral structure give excess false positives in map-to-map correlation tests. **a**, False-positive rate at the 5% level (dashed line) for simulated maps that are unrelated to the 28 annotations (correlation length 77 mm, bilateral coupling 0.9). Spins and shuffling: 1,000 maps; generative null models: the first 500 maps. Error bars are 95% confidence intervals from a bootstrap over maps. The hatched toolbox bar (†) uses the directional P value that the ENIGMA Toolbox reports; the solid bar uses a two-sided P value from the same null maps. Variogram, variogram matching [15]; Moran, Moran spectral randomization [49, 50]; ind., independent hemispheres; sym., symmetric variant (hatched). **b**, The same rates when the bilateral coupling of the simulated maps increases from 0 to 1 (500 maps at couplings 0, 0.5 and 1, and 1,000 at 0.9; conditions equally spaced on the x-axis; false-positive rate on a log scale; bands are 95% confidence intervals).

Relative to the symmetric spin, the loss of bilateral structure added 3 percentage points for the conventional spin (95% confidence interval 2.8–3.2) and 6 points for the toolbox spin. For a test of a single correlation the excess is thus real but modest.

If the excess is caused by bilateral symmetry, it should depend on how strongly the hemispheres are coupled. It did (Fig. 2b). The false-positive rate of the conventional spin rose from 6% when the simulated hemispheres were independent to 9% when they were identical. That of the toolbox spin rose from 7% to 13%, whereas the symmetric spin stayed at 6% throughout. The same ordering held at correlation lengths from 25 to 100 mm (Supplementary Fig. 6). It also held when the correspondence between hemispheres was only approximate, although every spin was then more liberal: 10% for the conventional spin and 8% for the three spins that keep bilateral structure (Supplementary Table 2).

The same reasoning applies to generative null models, which a widely used implementation applies to each hemisphere separately [8]. When the two hemispheres were generated with independent random numbers, the null maps had no bilateral structure (median bilateral correlation 0.00). The two generators then rejected 14% and 16% of true null hypotheses, more than either spin on the same maps (Fig. 2a). When both hemispheres received the same random numbers, as they do in neuromaps when a fixed integer seed is passed (Supplementary Note 1), the two generators rejected 6% and 9%. Their symmetric variants rejected 4% and 5%.

One further property of the toolbox procedure is unrelated to symmetry but adds to its error rate. Its P value is one-sided in the direction of the observed correlation, a definition that comes from the code of Váša et al. [11] and is not specific to the toolbox. Read as a two-sided P value and compared with 0.05, it rejected 19% of true null hypotheses (Fig. 2a; Supplementary Note 1). Doubling this P value gave 12%, as did a two-sided P value computed from the same null maps.

### 3.3 Homologous regions leak across cross-validation folds, and signal-free maps then appear predictable

We next turned to prediction. In cross-validation a model is fitted to some regions and tested on others, and what matters here is where the homologues of the test regions are. Under the four leaky schemes they were often in the training set. Homologue leakage was 100% for within-hemisphere blocks, 91% for random folds, 59% for spatial blocks and 48% for the distance-dependent split (Fig. 3a; Table 3). Under the three homologue-aware schemes, which assign homologous pairs as units, it was zero by construction. Spatial blocking alone does not prevent this form of leakage, and blocking within hemispheres maximizes it.

**Fig. 3.**
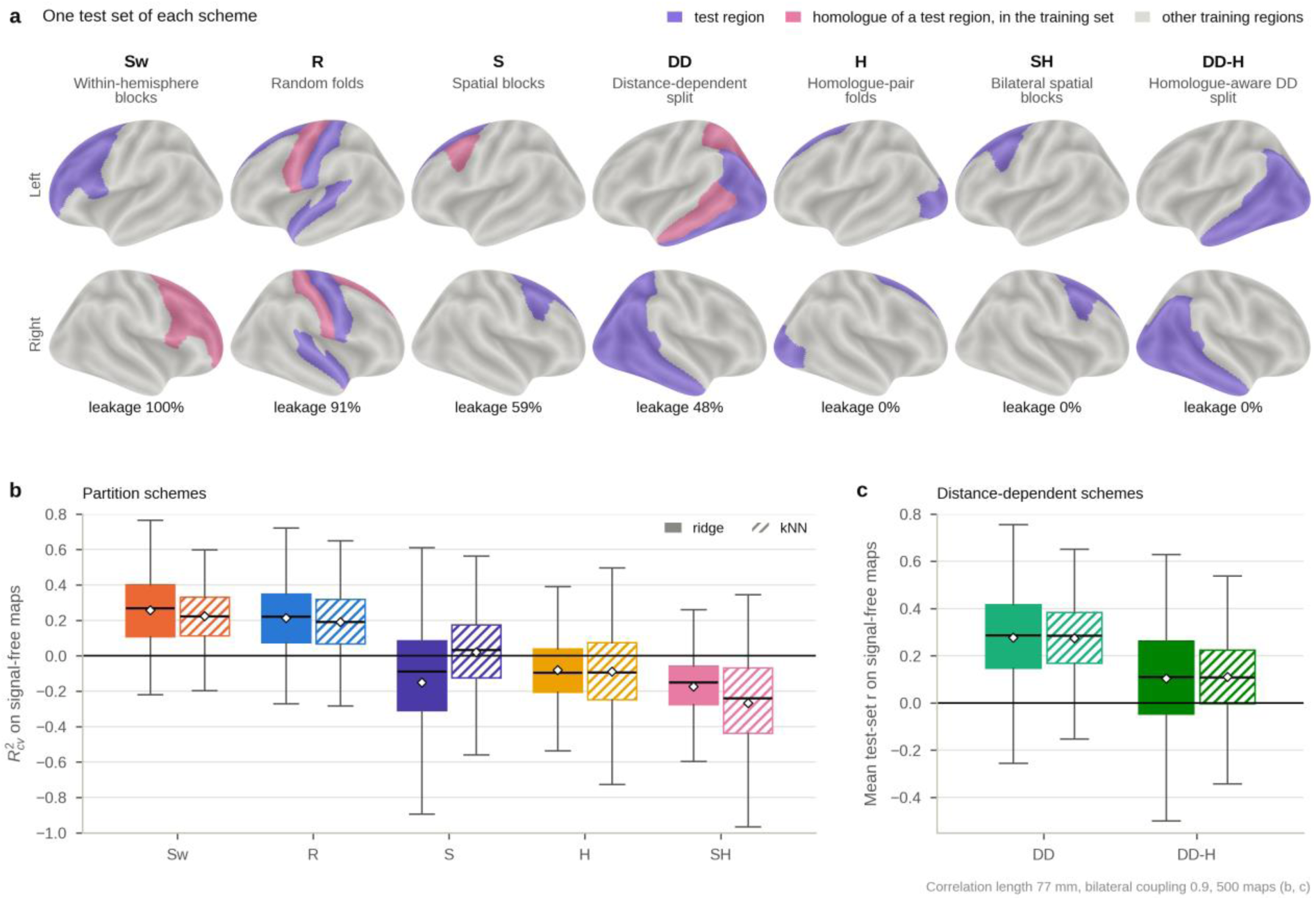
Homologous regions leak across cross-validation folds, and signal-free maps then appear predictable. **a**, One test set of each scheme (Table 3): the fold or split that contains the left superior frontal gyrus, on lateral views of the inflated cortex. Scheme codes are defined in Table 3. Leakage is the share of test regions whose homologue is in the training set, averaged over all test sets of the scheme (for random folds, over 100 random partitions). Schemes are ordered by leakage. **b**, Cross-validated R² of ridge regression and k-nearest-neighbour (kNN) regression for 500 signal-free maps (correlation length 77 mm, bilateral coupling 0.9). Boxes show the quartiles and the median, whiskers extend to the most extreme value within 1.5 interquartile ranges (values beyond the whiskers are not shown), and diamonds are means over all maps. **c**, The same for the two distance-dependent schemes, whose statistic is the mean correlation over test sets.

Leakage should allow a model to predict a signal-free map, because the homologue of a test region is in effect a noisy copy of it. For kNN regression the route is direct: in the space of the standardized annotations, the nearest neighbour of a region was its homologue for 65 of the 68 regions. This is what we found for the 500 signal-free maps (Fig. 3b, c). The mean cross-validated R² was 0.21 for ridge regression and 0.19 for kNN regression under random folds, and 0.26 and 0.22 under within-hemisphere blocks. Under the distance-dependent split, the mean test-set correlation was 0.28 for ridge regression and 0.27 for kNN regression. Values of this size would ordinarily be read as moderate predictive performance, yet the maps carried no signal.

Keeping homologues together removed this spurious performance under bilateral spatial blocks and reduced it under the distance-dependent split. Under bilateral spatial blocks the mean R²cv of the signal-free maps was below zero for both models. Under the homologue-aware distance-dependent split the mean test-set correlation fell from 0.28 to about 0.10, which is smaller but still above zero (Fig. 3b, c). Spatial blocks, which split most homologous pairs but separate neighbours, showed little or no spurious performance. The published form of the distance-dependent analysis, least squares on the receptor maps alone, behaved in the same way: its mean test-set correlation on signal-free maps was 0.22, against 0.06 for the homologue-aware variant (Supplementary Table 3).

### 3.4 False positives arise where homologue leakage meets a null model that loses bilateral structure

Spurious performance becomes a false positive only if the null model fails to reproduce it. A null model reproduces it when the null maps contain the same dependence that the scheme lets leak, because the null maps are then predicted as well as the observed map. Shuffling reproduces no dependence at all. It declared between 36% and 95% of the signal-free maps predictable under the four leaky schemes, and between 15% and 41% even under the three homologue-aware schemes (Fig. 4a, b). Shuffling was therefore invalid under every scheme.

**Fig. 4.**
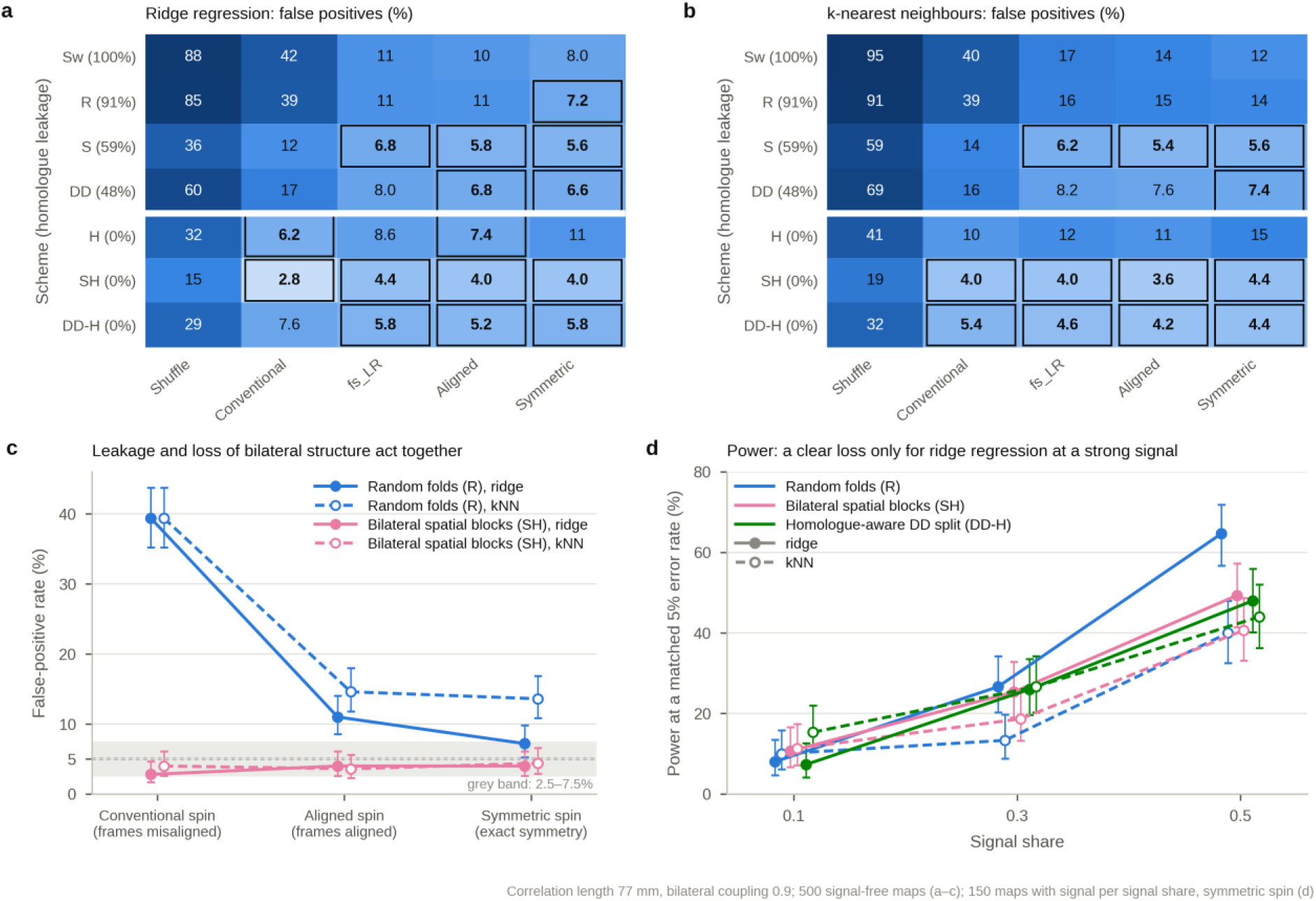
False positives arise where homologue leakage meets a null model that loses bilateral structure. **a**, **b**, False-positive rate (%) for every combination of cross-validation scheme (rows; codes as in Table 3, with homologue leakage in parentheses; for R, the mean over 100 random partitions) and null model (columns), for ridge regression (**a**) and kNN regression (**b**); 500 signal-free maps, 500 null maps per test. Outlined cells have an estimate within 2.5–7.5%; confidence intervals are in Supplementary Table 10a. The white line separates schemes that split homologous pairs (above) from schemes that keep them together (below). **c**, The two factors separated: false-positive rates under random folds (R) and bilateral spatial blocks (SH) when the null model is the conventional spin (sphere frames misaligned), the aligned spin or the symmetric spin. Error bars are Wilson 95% confidence intervals; the dashed line marks 5%. **d**, Power against the signal share for random folds and the two homologue-aware blocked schemes with the symmetric spin (filled symbols, ridge regression; open symbols, kNN regression; 150 maps with signal at each share), at a matched error rate: the threshold that gives exactly 5% false positives on the signal-free maps. Error bars are Wilson 95% confidence intervals; they do not include the sampling error of the threshold.

**Fig. 5.**
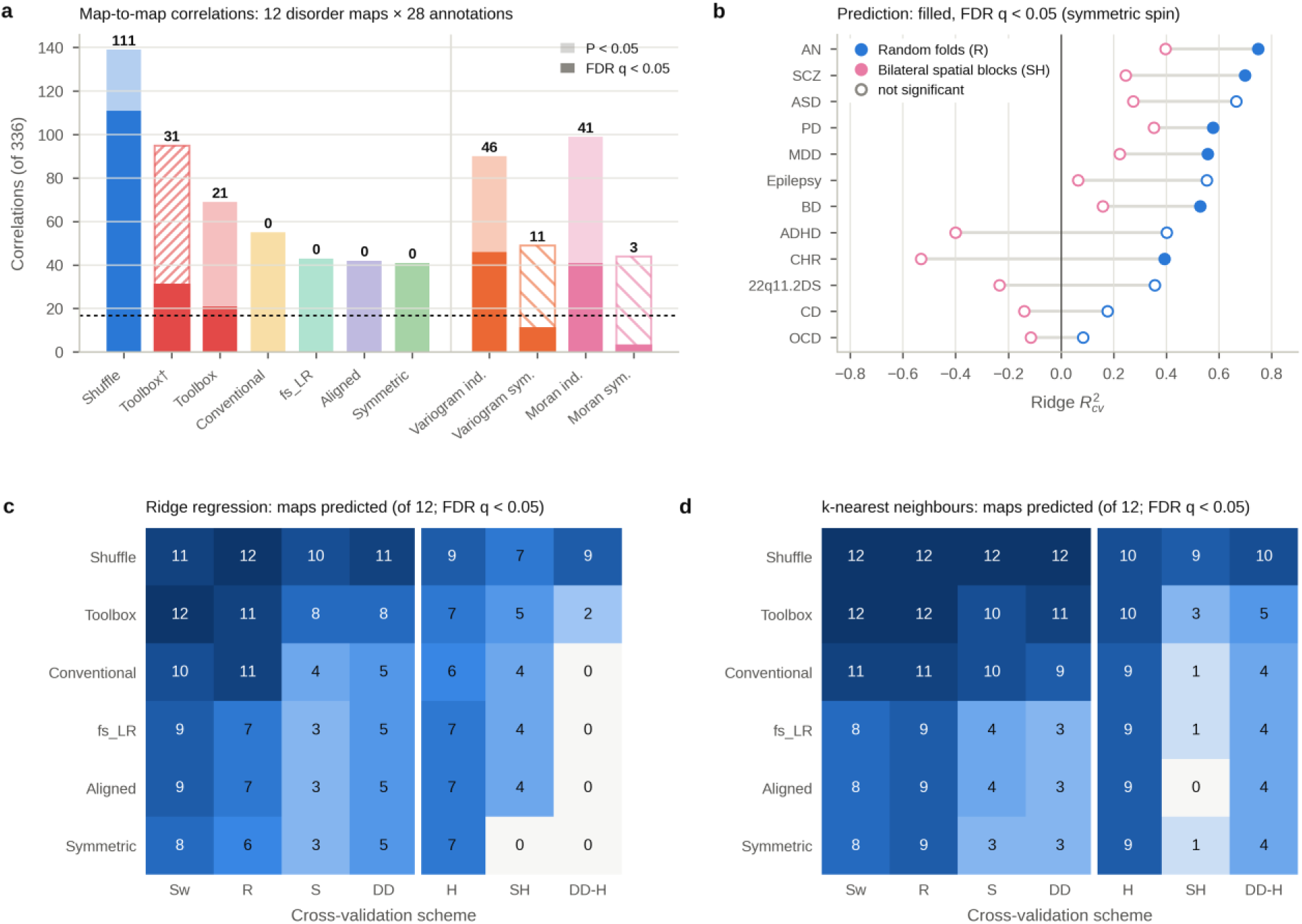
In the ENIGMA data, the number of significant findings depends on the testing protocol. **a**, Number of the 336 correlations between 12 disorder maps and 28 annotations that reach P < 0.05 (light) and remain significant after false-discovery-rate (FDR) correction (q < 0.05; dark; number above each bar) under each null model (10,000 null maps per test). The dashed line marks 5% of the tests. Null models are labelled as in Fig. 2a: Toolbox† (hatched), the directional P value that the toolbox returns (from the first 1,000 null maps, the toolbox’s default number of rotations); Toolbox, a two-sided P value from the same null maps; Variogram and Moran, the generative null models with independent hemispheres (ind.) or the symmetric variant (sym., hatched). **b**, Cross-validated R² of ridge regression for each disorder map under random folds (R; mean of 10 partitions) and bilateral spatial blocks (SH). Filled symbols are significant with the symmetric spin after FDR correction; 2,000 null maps per test, as in c and d. **c**, **d**, Number of the 12 disorder maps that are predicted significantly (FDR q < 0.05) under every combination of null model (rows) and scheme (columns; codes as in Table 3), for ridge regression (**c**) and kNN regression (**d**). AN, anorexia nervosa; SCZ, schizophrenia; ASD, autism spectrum disorder; PD, Parkinson’s disease; MDD, major depressive disorder; BD, bipolar disorder; ADHD, attention-deficit/hyperactivity disorder; CHR, clinical high risk for psychosis; 22q11.2DS, 22q11.2 deletion syndrome; CD, conduct disorder; OCD, obsessive–compulsive disorder.

The spins differ in how much bilateral structure they keep, which allowed us to separate the effect of frame misalignment from the effect of homologue leakage (Fig. 4c). Under random folds, the conventional spin declared 39% of the signal-free maps predictable with both models. Aligning the right sphere frame lowered this to 11% for ridge regression and 15% for kNN regression, and the symmetric spin gave 7% and 14%. Under bilateral spatial blocks, by contrast, all three spins gave 3–4%. Under homologue-pair folds, which keep homologues together without blocking, the conventional spin gave 6% for ridge regression and 10% for kNN regression, no more than the aligned spin (7% and 11%; Fig. 4a, b). Frame misalignment thus caused false positives only when homologues leaked. When they leaked, keeping bilateral structure was not always enough. Under random folds only the symmetric spin brought ridge regression close to the nominal level (7%); the fs_LR and aligned spins left it at 11%, and kNN regression stayed at 14–16% with all three. Under spatial blocks the three spins gave 5–7% for both models (Fig. 4a, b). The two factors interact, and the largest false-positive rates require both.

These statements hold for maps whose homologues correspond exactly. When the correspondence was only approximate (200 maps), the spins that keep bilateral structure compensated less for leakage: under random folds they gave 20–28%, against 7–16% with exact correspondence (Fig. 4a, b). The two homologue-aware blocked schemes were affected much less: they gave 4–9%, against 4–6% with exact correspondence (Supplementary Table 2).

Which protocols, then, keep the nominal error rate? Two of the homologue-aware schemes also separate test regions from training regions: bilateral spatial blocks and the homologue-aware distance-dependent split. These homologue-aware blocked schemes stayed at 4–6% with every spin that keeps bilateral structure, and at 3–8% even with the conventional spin (Fig. 4a, b). Homologue-pair folds, which keep homologues together but intersperse test and training regions, gave 7–15% with the same null models, because neighbouring regions still leak. Under these folds the symmetric spin was more liberal than the conventional spin (11% and 15%, against 6% and 10%), the reverse of their order under the leaky schemes; our analyses do not explain this reversal.

Spatial blocks, which split most homologous pairs but separate neighbours, were within the acceptable band with the three spins that keep bilateral structure (5–7%), but not with the conventional spin (12% for ridge regression and 14% for kNN regression). At 68 regions, keeping homologues together therefore mattered mainly when the null model loses bilateral structure; it also mattered at 360 regions (Section 3.6). At a correlation length of 50 mm the two homologue-aware blocked schemes again stayed within the acceptable band with every spin that keeps bilateral structure, and homologue-pair folds were then mostly within it as well (Supplementary Fig. 7). Generative null models followed this pattern only in part (Supplementary Table 4). With independent hemispheres they were liberal under random folds and within-hemisphere blocks and also under the homologue-aware distance-dependent split (12–14%), although not under bilateral spatial blocks. Their symmetric variants were not liberal under any scheme, and that of variogram matching fell below 2.5% under every scheme.

To find out whether this protection costs power, we added a known signal to simulated maps. We compared random folds with the two homologue-aware blocked schemes at a matched error rate (Fig. 4d; symmetric spin). At signal shares of 0.1 and 0.3, power under the two blocked schemes was close to, or above, power under random folds. At a signal share of 0.5, ridge regression lost power under the blocked schemes (49% and 48%, against 65% under random folds), whereas kNN regression did not (40–44% under all three schemes). At the matched error rate, the blocked schemes thus showed no clear loss of power for weak and moderate signals or for kNN regression. With 150 maps per signal share, a smaller loss cannot be ruled out.

Across all thresholds, however, ridge regression at a signal share of 0.3 separated maps with signal from signal-free maps less well under bilateral spatial blocks than under random folds (symmetric spin). The area under the receiver operating characteristic curve was 0.61 against 0.75, and 0.74 under the homologue-aware distance-dependent split. The cross-validated estimates under bilateral spatial blocks, in contrast, were much closer to the target defined in Section 2.5 (Supplementary Fig. 3).

### 3.5 The in-sample test of a multivariate model is affected more strongly

We then applied the in-sample test (Section 2.6) to the 500 signal-free maps, with the same null maps as before and those of the toolbox spin (Table 4). This test is the limiting case of leakage, because every region and its homologue are used to fit the model. With the conventional spin, the regression on the 28 annotations was significant for 51% of the maps, and the regression on the 19 receptor maps for 34%; with the toolbox spin the rates were 78% and 61%. With the fs_LR and aligned spins the rates were 10–11%, and with the symmetric spin 8% for both sets of predictors.

**Table 4.** The in-sample test: least-squares regression fitted to all regions, with R² tested against null maps. Simulated maps: 500 signal-free maps, significant at P < 0.05. ENIGMA maps: significant after false-discovery-rate correction across the 12 maps (q < 0.05).

| **Null model** | **Simulated maps significant, 28 annotations** | **Simulated maps significant, 19 receptor maps** | **ENIGMA maps significant (of 12), 28 annotations** | **ENIGMA maps significant (of 12), 19 receptor maps** |
|---|---|---|---|---|
| Shuffle | 96% | 87% | 12 | 12 |
| Conventional spin | 51% | 34% | 12 | 10 |
| Toolbox spin | 78% | 61% | 12 | 11 |
| fs_LR spin | 11% | 11% | 7 | 3 |
| Aligned spin | 11% | 10% | 7 | 3 |
| Symmetric spin | 8% | 8% | 5 | 1 |

Two further results qualify this finding (Supplementary Table 5). First, the excess depended on bilateral coupling. In 2,000 further maps at each coupling, the conventional spin rejected 6–7% of true null hypotheses without coupling, 20–25% at a coupling of 0.5 and 36–51% at 0.9. The symmetric spin stayed at 8–9% throughout. It thus removes the part of the excess that comes from bilateral structure. An excess of about 3 points remains, which is present without bilateral coupling and which our analyses do not explain.

Second, the many rejections with the conventional spin are not power. At a matched error rate, the regression on the 28 annotations detected a signal share of 0.5 in 55% of maps with the conventional spin and in 54% with the symmetric spin. Cross-validated ridge regression under random folds with the symmetric spin detected it in 65%.

### 3.6 In simulations on 360 regions, the remedies reduce the excess but do not remove it

We repeated the simulations on the 360-region Glasser parcellation to see whether smaller parcels reduce the influence of homologues (Supplementary Fig. 8). They did not. The sphere-frame offset was the same as for 68 regions (14°), and the conventional spin rejected 11% of true null hypotheses in tests of map-to-map correlation.

In cross-validation (300 maps, one partition per scheme), making spatial blocks bilateral lowered the false-positive rate of ridge regression from 28% to 10% with the conventional spin and from 14% to 9% with the symmetric spin. For kNN regression the rates fell from 84% and 31% to 12%.

The finer parcellation added a second problem. Even without bilateral coupling, parcel-level spins rejected 8–9% of true null hypotheses, and in cross-validation leakage between neighbouring parcels dominated. Without spatial blocking, grouping homologues changed nothing: with the symmetric spin, ridge regression gave 26% under random folds and under homologue-pair folds. No protocol reached the acceptable band. Bilateral spatial blocks with the symmetric spin came closest, at 9% for ridge regression and 12% for kNN regression. Analysing one value per homologous pair removes the homologue channel altogether. With 68 regions reduced to 34 in this way, spin tests of map-to-map correlation rejected 6% of true null hypotheses, and spin tests of prediction under spatial blocks 4% (Supplementary Fig. 9).

### 3.7 In the ENIGMA data, the number of significant findings depends on the testing protocol

We then applied every procedure to the ENIGMA data, beginning with the 336 correlations between disorder maps and annotations (Fig. 5a). After false-discovery-rate correction, 111 correlations were significant with shuffling, 21 with the toolbox spin (31 with the P value that the toolbox returns), and 46 and 41 with the two generative null models when the hemispheres were generated independently; with their symmetric variants, 11 and 3 were. None was significant with the conventional, fs_LR, aligned or symmetric spin. In these data, the conventional spin and the spins that keep bilateral structure thus led to the same conclusion. The absence of significant correlations after correction does not mean that the maps are unrelated to the annotations. With the symmetric spin, 41 of the 336 correlations reached P < 0.05 before correction, whereas a joint null model that keeps the dependence among the tests gave a median of 16 (P = 0.009). This joint null model keeps the dependence among the tests but not any excess of the symmetric spin itself, which rejected 6% of true null hypotheses in the simulations, so this P value may be somewhat too small. The disorder maps thus probably share some signal with the annotations, but less than the liberal null models suggest.

For prediction, the choice of scheme changed the estimate of performance. Across the 12 disorder maps, the median cross-validated R² of ridge regression was 0.54 under random folds and 0.11 under bilateral spatial blocks; for kNN regression it was 0.45 and 0.06 (Fig. 5b). The simulations produce a drop of this size both without signal (mean R²cv 0.21 against −0.17 for ridge regression) and with it (median R²cv 0.42 against −0.07 at a signal share of 0.3). The size of the drop therefore does not show whether a map carries signal.

The number of disorder maps declared predictable depended on the protocol even more strongly (Fig. 5c, d). With random folds and shuffling, all 12 maps were significantly predicted by both models. With random folds and the conventional spin, 11 were. With the two homologue-aware blocked schemes, and with any spin other than the toolbox spin, between 0 and 4 were.

The in-sample test showed the same dependence (Table 4). With the conventional spin, the regression on the receptor maps was significant for 10 of the 12 disorder maps after false-discovery-rate correction, and the regression on all 28 annotations for all 12. With the symmetric spin, 1 and 5 maps were significant. These comparisons show how strongly the conclusions depend on the protocol. They cannot show which protocol is right, because the true relations in the ENIGMA data are unknown; the simulations address that question. No correction was made across protocols, because the comparison is descriptive.

These differences were not sensitive to secondary choices (Supplementary Figs 4 and 5). The contrast between random folds and the homologue-aware blocked schemes remained with Holm correction [58], with other ridge penalties and numbers of neighbours and with random forests (8 against 1 significant maps). It also remained when noise on the scale of the reported standard errors was added to the maps.

### 3.8 Pre-specified hypotheses

The analysis plan contained seven predictions, grouped into five hypotheses (Section 2.9). Five were supported under the pre-specified decision rules and two were not (Supplementary Table 6). The difference between random folds and bilateral spatial blocks was not larger for kNN regression than for ridge regression (H1b). Nor did the symmetric spin keep the false-positive rate at or below 7.5% under every scheme (H3b). Of the four later hypotheses on generative null models, three were supported in full. The fourth (H6a), that null maps with independent hemispheres have a median absolute bilateral correlation below 0.2 in every disorder map, held for variogram matching but not for Moran spectral randomization, which exceeded 0.2 in 5 of the 12 maps. Its null correlations between hemispheres had no systematic sign (median 0.00) but varied more widely around zero than those of variogram matching; maps whose hemispheres are generated independently reach a median absolute correlation of 0.14 by chance.

Two results also changed between the pre-specified settings and the final ones. Under random folds, the conventional spin declared 24–27% of the signal-free maps predictable in the pre-specified simulation; with the final settings it declared 33% at the same correlation length (Supplementary Fig. 7) and 39% at 77 mm. In the ENIGMA data, the pre-specified analysis found four maps significantly predicted under bilateral spatial blocks with the symmetric spin, and the final analysis none. Supplementary Note 3 gives the details.

## 4. Discussion

Brain maps are nearly symmetric between hemispheres, and the two standard tools for relating them were miscalibrated when this symmetry was ignored. Spin tests computed on fsaverage spheres, and generative null models applied to each hemisphere separately, produced null maps that were less symmetric than real maps and rejected too many true null hypotheses. The excess was modest for a single correlation and large for multivariate analyses. With the conventional spin, a regression of a signal-free map on the annotations was significant for 34–51% of maps, and 39% of such maps were declared predictable under cross-validation with random folds. Null maps that keep bilateral structure, and folds that keep homologues together and are spatially blocked, reduced both problems. With 68 regions they brought the false-positive rates of cross-validated tests close to 5%; that of the in-sample test fell to 8% with the symmetric spin and to 10–11% with the fs_LR and aligned spins. The price was that ridge regression detected a strong signal less often (49% against 65% at a matched error rate). With 360 regions the same procedures reduced the excess but did not remove it.

The spin-test problem is geometric. FreeSurfer registers each hemisphere to its own spherical atlas [59], so the left and right fsaverage spheres are not mirror images of each other, whereas the fs_LR spheres were built so that the hemispheres correspond [46]. A mirrored rotation keeps homologous regions together only on mirror-symmetric frames. Taking the parcel centroids on fs_LR, or aligning the right fsaverage frame to the left by one rigid rotation, brought the false-positive rate of a correlation test to 6–7%. The symmetric spin avoids the question by moving homologous pairs together. A left–right symmetric FreeSurfer template exists [60] and may serve the same purpose, but we did not test it.

Parcel spins with a mirrored rotation on fsaverage spheres are what the ENIGMA Toolbox computes, and neuromaps takes parcel centroids on fsaverage by default (Supplementary Note 1). P values obtained in this way are likely to be too small for symmetric maps. Our evidence covers the one-to-one parcel spins that we tested, not vertex-level spins, parcel spins that allow a value to be used more than once, or surrogates built from geometric eigenmodes [16]. Generative null models applied to each hemisphere with independent random numbers, the neuromaps default, were more liberal than the spins; passing a fixed integer seed, which gives both hemispheres the same random numbers, lowered their error rate (Section 3.2). These findings complement work on other limitations of parcel-level spins [13, 17] and on surrogate generators [15, 16].

The sources of excess differed greatly in size. The largest were shuffling, the in-sample test with a spin that loses bilateral structure (34–51%) and leaky cross-validation tested with such a spin (39%). Next came a directional P value read as two-sided (19%) and generative null models with independent hemispheres (14–16%). The smallest was the frame offset of the conventional spin in a test of a single correlation (3 points).

The principle behind the cross-validation results is not new. When observations are dependent, those that depend on one another must fall on the same side of every split, and keeping homologous pairs together is grouped cross-validation [20]. Our contribution is to show that brain maps contain this grouping, that distance-based blocking does not respect it, that standard null models destroy it, and that the two errors interact. Homologous regions lie far apart on the cortical surface, yet they are nearly identical, so a scheme can separate neighbours and still train on a near-copy of every test region. Blocking within hemispheres was the extreme case. The distance-dependent split that is used in brain mapping [1, 12, 24, 61] placed the homologues of about half of its test regions in the training set. In its published form it gave a mean test-set correlation of 0.22 for signal-free maps. This baseline should be kept in mind when such correlations are read as evidence of out-of-sample prediction.

Leakage and the null model play different roles. Leakage biases the estimate of performance, whatever the null model. Whether the bias becomes a false positive depends on the null model: if the null maps carry the same leaked dependence, the bias cancels; if they do not, it appears as significance. This is why sphere-frame misalignment mattered only under leaky schemes. Two practical points follow. A null model that keeps bilateral structure can make the test of a leaky scheme approximately valid, as it did under spatial blocks, but it cannot make the estimate unbiased, so homologue-aware schemes remain necessary whenever the size of an effect is of interest. And at the calibrated correlation length and at 360 regions, grouping homologues was not sufficient without spatial blocking, because neighbours leak in the same way. kNN regression was the more affected model: with null models that keep bilateral structure it remained liberal under random folds and homologue-pair folds, but not under spatial blocks (Fig. 4b). Random and blocked schemes also answer different questions, interpolation within the sampled cortex and extrapolation to unseen territory [20], and blocked estimates can be pessimistic [23].

Counts of significant results in the ENIGMA data did not always mirror the simulations, for three reasons. First, a count of significant results is a coarse summary. Before correction, the number of correlations with P < 0.05 followed the ordering of the simulations: 139 with shuffling, 69 with the toolbox spin, 55 with the conventional spin and 41–43 with the spins that keep bilateral structure. False-discovery-rate correction, a threshold rule, turned these graded differences into 111, 21 and none. In prediction, likewise, for ridge regression under bilateral spatial blocks (Fig. 5c), four maps had q values of 0.046–0.049 with the conventional, fs_LR and aligned spins and 0.055 with the symmetric spin. Second, the real maps probably share some signal with the annotations, so some P values lie near the threshold, where small differences between null models matter most. Third, real maps depart from the stationary, isotropic fields of the simulations, and null models differ in which properties of a map they keep. This may be why the symmetric variants of the generative null models declared 11 and 3 correlations significant where the conventional, fs_LR, aligned and symmetric spins declared none, a difference that our simulations cannot adjudicate [9, 13].

These conclusions concern parcel-level analyses at 68 and 360 regions. At 360 regions, leakage between neighbouring parcels and an excess of parcel-level spins that is unrelated to homology left even the best protocol above the acceptable band (9–12%). Real data were analysed only at 68 regions, the resolution at which ENIGMA summary statistics are released. In these data the conventional spin changed the conclusions of multivariate analyses but not those of map-to-map correlations, where the practical consequences came from shuffling, the toolbox spin and generative null models with independent hemispheres (Section 3.7). The reanalysis cannot show which of these protocols is right; the simulations address that question. Our results do not overturn specific published findings, because published pipelines differ from ours in models, predictors, targets and null models.

Table 5 turns these results into recommendations and states the condition under which each holds. Three matter most. Keep a region and its homologue on the same side of every split, and block spatially. Use a null model that keeps the bilateral structure of the map, and check that it does. Do not test a cross-validated statistic by shuffling regions.

**Table 5.** Recommendations for region-level analyses of brain maps.

|  | **Recommendation** | **Condition or limit** |
|---|---|---|
| 1 | Report the bilateral correlation of every map, and treat homologous regions as dependent observations. | Applies to any parcellation with homologous regions. |
| 2 | For spin tests, take parcel centroids on spheres whose hemispheres correspond (fs_LR), align the sphere frames, or use a symmetric spin. Check that the null maps reproduce the bilateral correlation of the map. | The aligned and symmetric spins need one-to-one homologous regions. Parcel-level spins stay above 5% even then (6–7% at 68 regions, within the acceptable band; 8–9% at 360). |
| 3 | Do not generate the two hemispheres of a generative null model independently. Apply the generator to the sum and the difference of homologous values, and report the random seed. | Tested for variogram matching and Moran spectral randomization. In the ENIGMA data these variants declared more correlations significant than the spins that keep bilateral structure (11 and 3 against none), which our simulations cannot adjudicate. |
| 4 | Report two-sided P values for map-to-map correlations unless a direction was specified in advance. | — |
| 5 | Do not test a cross-validated statistic by shuffling regions. | Shuffling was invalid under every scheme. |
| 6 | When a model is fitted to all regions and its R<sup>2</sup> is tested against null maps, use a null model that keeps bilateral structure, preferably the symmetric spin. | The symmetric spin lowered the false-positive rate from 34–51% to 8%, not to 5%; the fs_LR and aligned spins lowered it to 10–11%. |
| 7 | Keep a region and its homologue on the same side of every split, and separate test regions from training regions (bilateral spatial blocks or a homologue-aware distance-dependent split). Report the homologue leakage of the scheme. | Grouping homologues without spatial blocking was not sufficient at the calibrated correlation length or at 360 regions, although it mostly was at 50 mm. At 68 regions ordinary spatial blocks were also acceptable with a null model that keeps bilateral structure, but not with the conventional spin. At 360 regions bilateral spatial blocks reduced the excess but did not remove it (9–12%); the distance-dependent splits were not run at that resolution. Ridge regression lost power for strong signals (48–49% against 65% under random folds at a matched error rate). Blocked estimates concern extrapolation and can be pessimistic. |
| 8 | Tune every data-dependent step inside the training set with folds of the same kind as the outer folds, and repeat the whole analysis for every null map. | Otherwise performance under homologue-pair folds and blocked schemes is underestimated. Our distance-dependent splits were tuned with single regions or homologous pairs, not with blocks. |
| 9 | Report effect sizes relative to the null maps, not only the number of significant maps. | Counts change abruptly near the significance threshold. |
| 10 | As a simpler alternative, analyse one value per homologous pair with spatial blocks. | Only when lateralized effects are not of interest; the sample is halved. |

The study has limitations. The simulations assume stationary, isotropic Gaussian fields with exact correspondence between homologues; when the correspondence was only approximate, every spin was more liberal and null models compensated less for leaky schemes (Sections 3.2 and 3.4). Parcel-level spins remained above the nominal level even when bilateral structure was kept (6–7% at 68 regions) [13, 17]. The excess that the symmetric spin left in the in-sample test (8%) was present without bilateral coupling and remains unexplained. The 360-region simulations assumed the bilateral coupling of the 68-region maps and used simulated annotations. Spatial blocks, bilateral spatial blocks and within-hemisphere blocks were each a single k-means partition, and we did not vary the number of blocks; results close to the significance threshold may depend on this choice. We did not evaluate vertex-level spins or spins based on volumetric centroids. The aligned and symmetric spins require a parcellation with one-to-one homologous regions, and in the symmetric spin the right hemisphere inherits the geometry of the left. Finally, cortical regions form a finite, fully observed population, so the out-of-sample performance that cross-validation estimates [62] is, across regions, a modelling construct (Section 2.5).

## 5. Conclusions

A cortical region and its contralateral homologue are near-duplicates, and both the null model and the cross-validation scheme must take this into account. In our simulations, these two choices changed false-positive rates more than the choice between a linear and a non-linear prediction model; in the ENIGMA data, they changed the conclusions for both models. Reporting these two choices, together with the bilateral correlation of every map analysed, costs little and makes associations between brain maps easier to separate from artefacts of spatial and bilateral redundancy.

## List of abbreviations

AI: artificial intelligence
ENIGMA: Enhancing Neuro Imaging Genetics through Meta-Analysis
FDR: false-discovery rate
kNN: k-nearest neighbour
MEG: magnetoencephalography
PET: positron emission tomography
R²cv: cross-validated coefficient of determination
SSE: sum of squared errors
SST: total sum of squares.

## Declarations

### Ethics approval and consent to participate

Not applicable. The study used only publicly released group-level summary statistics and group-average maps; no individual-level human data were analysed.

### Consent for publication

Not applicable.

### Availability of data and materials

All input data are publicly available. ENIGMA summary statistics, Human Connectome Project connectivity matrices, fsaverage5 and fs_LR surfaces and parcellations were obtained from the ENIGMA Toolbox (https://github.com/MICA-MNI/ENIGMA, commit b08974b; BSD-3-Clause licence; Human Connectome Project data are subject to the HCP Open Access Data Use Terms). Receptor, MEG and cytoarchitectonic annotations were obtained from https://github.com/netneurolab/hansen_receptors (commit f8b41da; CC BY-NC-SA 4.0 licence). Only group-level connectivity matrices redistributed by the ENIGMA Toolbox were used; no restricted-access or individual-level Human Connectome Project data were used.

All analysis code, the derived data, all result files, the source data of every figure and the complete set of supplementary tables (Additional file 2) are available at https://github.com/winterdrops/hemispheric-homology-brain-maps (release v1.1.1) and archived at Zenodo (https://doi.org/10.5281/zenodo.24450245) [63] under the MIT licence; derived data and results that incorporate the receptor atlas are shared under CC BY-NC-SA 4.0. A single script, run_all.py, reruns every analysis and regenerates the result files, figures and supplementary tables. The null models and cross-validation schemes recommended in Table 5 are implemented in the hemisafe package (version 0.2.1, MIT licence), included in that archive under Codes/hemisafe/. The pre-specified analysis plan is in plan/ of the same archive, together with plan/SHA256SUMS.txt, a manifest that records the SHA-256 digest of each archived plan file; the digest of the original plan file is given in the plan itself.

### Authors’ contributions

YSİ conceived and designed the study, wrote the analysis code and the hemisafe package, performed all analyses, prepared all figures and tables, and wrote the manuscript and the Supplementary Information. The author read and approved the final manuscript.

## Supporting information

Additional file 3: Supplementary Data 2 (REFORMS and DOME reporting checklists)

## Acknowledgements

We thank the ENIGMA working groups and their participants for openly available summary statistics, the developers of the ENIGMA Toolbox and neuromaps, and J. Y. Hansen and colleagues and the original PET data contributors for sharing receptor maps. Data were provided in part by the Human Connectome Project, WU-Minn Consortium (Principal Investigators: David Van Essen and Kamil Ugurbil; 1U54MH091657) funded by the 16 NIH Institutes and Centers that support the NIH Blueprint for Neuroscience Research; and by the McDonnell Center for Systems Neuroscience at Washington University.

## Additional files

Additional file 1 (PDF). Supplementary Information: Supplementary Methods, Supplementary Notes 1–4 and Supplementary Figs 1–14.

Additional file 2 (XLSX). Supplementary Data 1: Supplementary Tables 1–16, one sheet per table with its caption and notes.

Additional file 3 (PDF). Supplementary Data 2: completed REFORMS and DOME reporting checklists.

