## Additional file 1: Supplementary Information (Supplementary Methods, Notes 1-4, Figs 1-14) for "Ignoring hemispheric homology miscalibrates parcel-level null models and cross-validation of brain maps: a simulation study and reanalysis"


Yavuz Selim İşler


#### Contents


Supplementary Methods

Supplementary Notes 1–4

Supplementary Figures 1–14

Supplementary References


Supplementary Tables 1–16 are provided in Supplementary Data 1 (Additional file 2, a spreadsheet file with one sheet per table, each with its caption and notes). Supplementary Tables 1–6 are cited in the text of the article and Supplementary Table 10a in the legend of Fig. 4.

### Supplementary Methods

The sections below give the details that the Methods of the article summarize. Scheme codes (R, S, Sw, DD, H, SH, DD-H) are those of Table 3 of the article. $\lambda$ is the correlation length, $\rho$ the bilateral coupling and s the signal share.

#### Selection of the disorder maps and annotations

The twelve disorder maps were obtained from the ENIGMA Toolbox [1] (GitHub commit b08974b). A fixed rule chose one map per condition: the broadest case–control contrast (all ages, or adults if no all-ages map existed), with meta-analytic rather than mega-analytic estimates when both existed. Schizotypy (not a case–control contrast) and epilepsy subtypes (nested within the epilepsy map) were excluded. Where Hansen et al. [2, 3] had used the same source file, our extraction matched theirs exactly (their ADHD map is the adult map). Supplementary Table 1 lists the maps. Region-wise standard errors of the d values were taken from the reported confidence intervals (six maps), from the reported standard errors where these agreed with the reported P values (two maps), or otherwise from the reported sample sizes [4] (four maps), because some published "standard error" columns were not standard errors of d (Supplementary Note 4; Supplementary Table 14).

#### Geometry

For every region we computed the centroid of its vertices on the fsaverage5 sphere and on the fs_LR 32k (Conte69) sphere [5], both distributed with the ENIGMA Toolbox; its centroid on the fsaverage5 pial surface; and geodesic distances between regions within each hemisphere. A geodesic distance is the length of the shortest path along the edges of the pial surface mesh between the vertices closest to the two region centroids. The deviation of homologous centroids from mirror symmetry is given in Supplementary Table 7.

#### Calibration of the correlation length

Within-hemisphere autocorrelation was summarized by an exponential correlogram, $\exp(-d/\lambda)$, fitted by least squares to the products of z-scored values of all within-hemisphere region pairs as a function of geodesic distance d. Because this plug-in estimator is biased low in small, mean-centred samples, the generating correlation length was calibrated by simulation: we generated maps over a grid of $\lambda$, applied the same estimator and chose the $\lambda$ whose simulated estimates matched the empirical estimate of the disorder maps (51.5 mm), giving 77 mm (Supplementary Fig. 1).

#### Simulations

Tests of map-to-map correlation used 1,000 signal-free maps at $\lambda = 77$ mm and $\rho = 0.9$, and 500 maps in each of six further conditions ($\lambda = 25$, 50 and 100 mm at $\rho = 0.9$; $\rho = 0$, 0.5 and 1 at $\lambda = 77$ mm). Each map was correlated with each of the 28 annotations, and each null model used 1,000 null maps (Supplementary Tables 8a and 8b; Supplementary Fig. 6). As a robustness check, the annotations were replaced by 28 simulated maps from the same generator.

Tests of cross-validated prediction used 500 signal-free maps at $\lambda = 77$ mm and the first 500 maps of the pre-specified simulation at $\lambda = 50$ mm (both $\rho = 0.9$), with both models, all seven schemes and five null models (shuffling and the conventional, fs_LR, aligned and symmetric spins), and 500 null maps per test (Supplementary Tables 9a and 10a; Supplementary Fig. 7). The comparison of inner folds (Supplementary Fig. 2) used the first 200 maps of the pre-specified simulation at $\lambda = 50$ mm.

The generative null models were evaluated on the first 500 maps of the correlation simulation at $\rho = 0.9$ and the first 250 at $\rho = 0$ (500 null maps), on the 336 ENIGMA correlations (10,000 null maps) and on the first 200 maps of the cross-validation simulation at $\lambda = 77$ mm (random folds, within-hemisphere blocks, bilateral spatial blocks and the homologue-aware distance-dependent split; 500 null maps) (Supplementary Tables 4a–4c).

Maps with signal were generated at three signal shares (0.1, 0.3 and 0.5), with 150 maps at each. They were analysed under six schemes (R, H, SH, Sw, DD and DD-H) with the conventional, fs_LR and symmetric spins (500 null maps each).

In the main generator the hemispheres are coupled exactly through homologous pairs. A second generator made the correspondence approximate: each right-hemisphere region was coupled to a spatially blurred image of the left hemisphere (Gaussian kernel, $\tau = 20$ mm, on distances between mirrored right-hemisphere centroids and left-hemisphere centroids). It was used with 500 maps for tests of map-to-map correlation and 200 maps for cross-validation under four schemes (R, Sw, SH and DD-H) (Supplementary Tables 2a and 2b).

#### Null models

The conventional spin rotates the fsaverage5 sphere centroids of the left hemisphere at random, applies the mirror-image rotation to the right hemisphere, and re-assigns each hemisphere to parcels with the Hungarian algorithm. The rotation scheme is that of Alexander-Bloch et al. [6]; the Hungarian re-assignment of parcel centroids was introduced by Markello and Mišić [7]. The toolbox spin is the procedure of the ENIGMA Toolbox (commit b08974b), re-implemented line by line: greedy "max–min" re-assignment on unnormalized fsaverage5 centroids. The functions of the toolbox reproduce the code released by Váša et al. [8] (github.com/frantisekvasa/rotate_parcellation), including its P value. The re-implementation reproduced the permutations and P values of the toolbox exactly for identical random numbers (Supplementary Note 1). The fs_LR spin is the conventional spin on fs_LR centroids. The aligned spin is the conventional spin after alignment of the fsaverage5 right-hemisphere centroids with the Kabsch algorithm. In the symmetric spin the left hemisphere is rotated and re-assigned, and the homologous permutation is applied to the right hemisphere.

The generative null models were variogram matching (BrainSMASH v0.11, class Base with default parameters) [9] and Moran spectral randomization (BrainSpace v0.2.1; singleton procedure, inverse-distance weights) [10, 11], with the settings that neuromaps (v0.0.7) uses for surface data [12]: each hemisphere is generated separately from its geodesic distance matrix. We evaluated independent random numbers for the two hemispheres (the neuromaps default), the same random numbers for both (as when a fixed integer seed is passed) and, for BrainSMASH, the whole brain with Euclidean distances between parcel centroids. In the symmetric variant, let $x_L$ be the 34 left-hemisphere values of a map and $x_R$ the values of their right-hemisphere homologues, in the same order. Each generator was applied to the half-sum $u = (x_L + x_R)/2$ and to the half-difference $v = (x_L - x_R)/2$, using the mean of the two hemispheric distance matrices and independent random numbers for the two, giving surrogate maps $u'$ and $v'$; for the three disorder maps whose hemispheres are identical, $v$ is zero and $v'$ was set to zero. The null map has left-hemisphere values $x_L' = u' + v'$ and right-hemisphere values $x_R' = u' - v'$. Because $\mathrm{cov}(x_L', x_R') = \mathrm{var}(u') - \mathrm{var}(v')$, this keeps the bilateral covariance exactly when the generator reproduces the variances of $u$ and $v$. Moran spectral randomization, as configured here, does. Variogram matching with default parameters centres its surrogates but does not rescale them, so its symmetric variant kept bilateral structure only partly for some maps (Supplementary Table 4a; Table 2 of the article, 'Mostly kept').

Monte Carlo P values used absolute values for two-sided tests and counted null values within $10^{-12}$ of the observed one as ties. The toolbox procedure was also evaluated exactly as implemented, with a P value that is one-sided in the direction of the observed correlation, has no +1 correction and is averaged over spinning either map.

#### Cross-validation schemes

Five schemes are 10-fold partitions. Under random folds (R), regions are assigned to folds at random. Under homologue-pair folds (H), the 34 homologous pairs are assigned to folds at random. Spatial blocks (S) are k-means clusters ($k = 10$) of the surface centroids. Bilateral spatial blocks (SH) are k-means clusters ($k = 10$) of mirrored pair centroids ($|x|, y, z$), so that every fold is a contiguous bilateral block. Within-hemisphere blocks (Sw) are five k-means blocks in each hemisphere, so that the homologue of every test region is in the training set. Because single random partitions vary, notably in how many homologues share a fold, the two random schemes were repeated over several random partitions (10 for the ENIGMA data, 5 in simulations). The test statistic was the mean over partitions, and every null map was evaluated on the same partitions.

The distance-dependent split (DD) follows the construction of Hansen et al. [2, 13]: for each of the 68 regions, the 51 regions nearest to it (Euclidean distance between surface centroids, itself included) form the training set and the remaining 17 the test set. In the homologue-aware variant (DD-H), the same construction is applied to the 34 homologous pairs using mirrored pair centroids (25 training and 9 test pairs per split). In the original implementation, ordinary least squares on 19 receptor maps was fitted without tuning, test-set correlations were reported descriptively and significance was assessed by spin tests of in-sample fits [2]. We re-implemented this model (Supplementary Tables 3a and 3b) and, in addition, tested the mean test-set correlation of every model against null maps.

#### Models and tuning

All preprocessing took place inside training sets; annotations were standardized with the mean and standard deviation of the training regions. Ridge regression [14] had an unpenalized intercept and a penalty chosen from 25 log-spaced values between $10^{-2}$ and $10^{4}$. In the pre-specified analysis the penalty was chosen by leave-one-out cross-validation within each training set. In all later analyses the inner folds matched the outer scheme: leave-one-out for random folds, leave-one-pair-out for homologue-pair folds and the homologue-aware distance-dependent split, and leave-one-block-out, using the remaining outer folds, for the three blocked schemes. The distance-dependent split used leave-one-out tuning, as is common practice. Inner errors were computed in closed form, $e_G = (I - H_{GG})^{-1}(y_G - \hat{y}_G)$ for a held-out group G with hat matrix H, with the standardization of the training set held fixed. They matched explicit refits to within $5 \times 10^{-15}$. Because the two distance-dependent schemes also differ in their inner folds, their contrast was additionally examined with the untuned least-squares model.

kNN regression used $k = 5$ neighbours with uniform weights and Euclidean distance. Random forests [15] used 100 trees, one third of the features per split, a minimum leaf size of 3 and bootstrap sampling; an alternative setting used $\sqrt{p}$ features per split and a minimum leaf size of 1. Ridge and kNN predictions are linear in the target for fixed folds (ridge up to the choice of penalty for each target), which allowed thousands of null maps to be evaluated at once. The implementation agreed with scikit-learn (Ridge with the same penalty; KNeighborsRegressor) to floating-point precision (Codes/check.py).

#### Further performance statistics

In addition to $R^2cv$, the result files report a same-fold skill score, $1 - SSE/SSE_0$, where $SSE_0$ is the error of predicting each test fold with the mean of its training set; the root-mean-square error; the mean absolute error; the Pearson and Spearman correlations between observed and predicted values; and the calibration slope and intercept (Supplementary Table 12a). For the two distance-dependent schemes the mean test-set $R^2$ and skill are reported descriptively (Supplementary Table 12b).

#### Evaluation of the tests

A test rejected the null hypothesis when $P < 0.05$. P values equal to 0.05, which occur only with the directional P value of the toolbox, were not counted as rejections. False-positive rates are reported with Wilson 95% confidence intervals [16] and Monte Carlo standard errors. Following Bradley [17], a rate was classified as liberal if the whole confidence interval lay above 7.5%, conservative if it lay below 2.5%, acceptable if the point estimate lay within 2.5–7.5%, and borderline otherwise. Rates were compared with 5% by exact two-sided binomial tests with Holm correction [18] (Supplementary Table 10a).

In tests of map-to-map correlation the 28 tests on the same map are dependent. Confidence intervals were therefore obtained by bootstrapping maps (2,000 resamples), comparisons with 5% used one-sample t-tests on per-map rejection proportions, and null models were compared with Wilcoxon signed-rank tests [19] on the same proportions (Supplementary Tables 8a and 8b). For the joint null model of the 336 ENIGMA correlations, each null draw was treated in turn as pseudo-observed data, with P values computed against the remaining draws (Supplementary Table 8c).

Rejections by two protocols on the same maps were compared with exact McNemar tests [20], and rejections across all null models with Cochran's Q test [21] (Supplementary Tables 10b and 10c). Statistics of signal-free maps were compared between schemes with Wilcoxon signed-rank tests and Hodges–Lehmann estimates [22], and across the five partition schemes with Friedman tests and Nemenyi post hoc comparisons; Holm correction was applied within each family of contrasts (Supplementary Tables 9b and 9c).

#### Maps with signal

Every protocol was treated as a classifier of maps with and without signal. Its score was the z-score of the observed statistic relative to the null maps of the same map. We report receiver operating characteristic (ROC) curves and the area under the curve (AUC), with stratified bootstrap confidence intervals (1,000 resamples) and paired bootstrap tests of AUC differences between schemes, Holm-corrected (Supplementary Fig. 3a; Supplementary Fig. 10; Supplementary Tables 11a and 11b). Confusion matrices were computed at the nominal threshold ($P < 0.05$) and at the threshold used for power in the article: the 95th percentile of the z-scores of the 500 signal-free maps, which fixes the false-positive rate at exactly 5% for every protocol. The z-score standardizes the observed statistic by the mean and standard deviation of its null maps; the sampling error of the threshold is not included in the confidence intervals for power. A percentile of the P values cannot do this, because Monte Carlo P values from 500 null maps are discrete and tie at their lower end. From the confusion matrices we derived sensitivity, specificity, balanced accuracy, the Matthews correlation coefficient and positive and negative predictive values at 10% and 50% prevalence (Supplementary Fig. 3b; Supplementary Table 11c).

The accuracy of the performance estimate was assessed by comparing the cross-validated skill score with two benchmarks: the realized signal share, and a replicate $R^2$. For the replicate $R^2$, the model was fitted to the whole map and evaluated on an independent replicate with the same signal and a new noise field. For ridge regression, the penalty of this whole-map fit was chosen by leave-one-pair-out error, the homologue-aware counterpart of leave-one-out. We also report plain leave-one-out tuning and the single penalty per signal share that maximized the median replicate $R^2$, which is chosen in hindsight and is an upper bound (Supplementary Fig. 3c; Supplementary Table 11d).

#### In-sample test

The in-sample test fits a least-squares regression with an intercept to all 68 regions and compares its $R^2$ with the $R^2$ of the same regression fitted to each null map; the P value is one-sided. For a fixed set of predictors, adjusted $R^2$ is a monotone function of $R^2$ and gives the same P values. Two sets of predictors were used: the 28 annotations and the 19 PET maps. The six MEG maps sum to one in every region, so the 28 annotations span 27 dimensions, and the fit used an orthonormal basis of this space. The test was applied to four sets of maps. The first was the 500 signal-free maps of the cross-validation simulation, with the same null maps and with the toolbox spin added (500 null maps; the one-sided Monte Carlo P value of the other spins). The second comprised 2,000 further signal-free maps at each of three values of the bilateral coupling ($\rho = 0$, 0.5 and 0.9; $\lambda = 77$ mm), tested with the same null maps. The third was the maps with signal, for which power at a matched error rate was computed as for the cross-validated statistics. In these maps the signal is built from three of the 28 annotations, so the model with 19 receptor maps does not always contain it. The fourth was the 12 disorder maps, tested with the null maps of the reanalysis (2,000 per null model) and false-discovery-rate correction across the 12 maps (Supplementary Tables 5a–5c).

#### Other spatial resolutions

For one value per homologous pair, every map (targets and annotations) was averaged over the two homologues or restricted to the left hemisphere (34 regions; left-hemisphere geometry). Tests used shuffling and a spin of the left fsaverage5 sphere (Hungarian re-assignment). Cross-validation used random folds (five partitions in simulations, ten for the ENIGMA data), spatial blocks (k-means, $k = 10$) and the distance-dependent split within the hemisphere (25 training regions). We reused the maps of the main simulations (correlation tests: first 500 maps at $\lambda = 77$ mm and $\rho = 0.9$, 1,000 null maps; cross-validation: the 500 signal-free maps and the maps with signal, 500 null maps) and the ENIGMA data (10,000 and 2,000 null maps) (Supplementary Fig. 9; Supplementary Tables 15a–15e).

For the finer parcellation, geometry was computed for the Glasser parcellation [23] (360 regions, 180 homologous pairs) on fsaverage5. Because the annotations are not available at this resolution, we tested 500 signal-free maps ($\lambda = 77$ mm; $\rho = 0.9$, and $\rho = 0$ for correlation tests) against 28 simulated annotation maps ($\rho = 0.9$) with shuffling and all five spins (1,000 null maps). Cross-validation used the first 300 maps at $\rho = 0.9$, five schemes (R, H, S, SH and Sw) with one partition each, and shuffling and the conventional and symmetric spins (500 null maps). With 180 pairs, the share of homologues that share a random fold hardly varies between partitions. The distance-dependent schemes, whose cost grows with the number of regions, were not run (Supplementary Fig. 8; Supplementary Tables 16a and 16b).

##### Analysis of the ENIGMA data

The 12 disorder maps were predicted from all 28 annotations and from the 19 receptor maps alone, with ridge and kNN regression, under all seven schemes and six permutation null models (2,000 null maps each) (Supplementary Tables 12a–12c). Holm's procedure is reported alongside false-discovery-rate correction. Because the disorder maps are correlated, we also report their effective number [24], which is about 10.

Random forests were evaluated under random folds (five partitions; 300 null maps) and bilateral spatial blocks (500 null maps) with the symmetric spin, and with the alternative setting under bilateral spatial blocks (500 null maps) (Supplementary Fig. 4b; Supplementary Table 13c). The hyper-parameter analysis widened the ridge grid ($10^{-3}$ to $10^{6}$; 37 values) and varied $k$ (3, 10 and 20) (Supplementary Fig. 5a; Supplementary Table 13a).

In the noise analysis, each disorder map was replaced 100 times by a perturbed copy, $d^* = d + se \cdot \varepsilon$. Here $d$ is the effect size of a region, $se$ is its standard error (Supplementary Note 4) and $\varepsilon$ is a standard normal random number, drawn independently for each region. For the three maps whose hemispheres are identical, one number was drawn per homologous pair. Correlated errors between homologues in the other maps were not modelled (Supplementary Fig. 5b; Supplementary Table 13b). This analysis tests the stability of the conclusions; it does not remove measurement error.

##### Software and reproducibility

No statistical method was used to predetermine sample sizes. The number of simulated maps was chosen so that the Monte Carlo standard error of a 5% rejection rate was about 1 percentage point (0.7 points for 1,000 maps). No data were excluded beyond the rules stated above; randomization and blinding do not apply. Reporting follows the REFORMS [25] and DOME [26] recommendations and recommendations for predictive neuroimaging [27]; items that do not apply to a study of simulations and public summary statistics are marked as not applicable in the checklists. Analyses used Python 3.11 with NumPy 2.4, SciPy 1.17, pandas 3.0, scikit-learn 1.8, statsmodels 0.15, BrainSMASH 0.11, BrainSpace 0.2.1, nibabel 5.4, nilearn 0.14 and matplotlib 3.10, with fixed random seeds throughout. Reruns on Linux and Windows agreed to within floating-point precision.

#### Supplementary Note 1

##### How common software implements parcel-level null models

We inspected the Python implementations of two widely used toolboxes. In the ENIGMA Toolbox (commit b08974b), spin_test loads the fsaverage5 spheres (the documentation recommends the same for Conte69 data), computes parcel centroids as the mean of vertex coordinates (centroid_extraction_sphere), rotates the left hemisphere at random and applies the mirrored rotation to the right hemisphere, and re-assigns parcels greedily (rotate_parcellation). Its P value (perm_sphere_p) is the fraction of null correlations more extreme than the observed one in the direction of the observed correlation, computed separately for spinning either map and then averaged, without the +1 correction. In neuromaps (commit ffcc2e0), the parcellated spin null models default to the fsaverage atlas, and gen_spinsamples applies the mirrored rotation to the right hemisphere. For generative null models on surface data, neuromaps (v0.0.7, _make_surrogates) generates BrainSMASH (burt2020) and Moran (moran) surrogates separately for each hemisphere, from that hemisphere's distance matrix, and passes the same seed argument to both hemispheres. With the default seed=None, the two hemispheres therefore receive independent random numbers; with a fixed integer seed they receive identical ones, which partly keeps bilateral structure when the parcels of both hemispheres are listed in homologous order, as in the Desikan–Killiany atlas.

Our re-implementation of the ENIGMA Toolbox procedure reproduced the toolbox's permutations and P values exactly when both were given the same random numbers (unit tests in check.py). The re-assignment rule and the directional P value of the ENIGMA Toolbox are those of the code of Váša et al. [8] and are therefore not specific to this toolbox. Both toolboxes behave as documented; the problem arises from the interaction of the mirrored rotation with hemisphere-specific sphere frames, and from reading a directional P value as two-sided. Users can avoid it by computing spins on fs_LR centroids, aligning the frames or using the symmetric spin, by applying generative null models to the sum and the difference of homologous values (function symmetric_surrogates in hemisafe), and by doubling directional P values for non-directional hypotheses.

For the directional P value of the ENIGMA Toolbox, null correlations within $10^{-12}$ of the observed correlation are treated as equal and excluded from the strict-tail count. This also applies to exact ties for the ordinal Mesulam classification. The Monte Carlo P values used for the other tests count ties towards the tail probability.

#### Supplementary Note 2

##### Pre-specified analysis plan and deviations

Before any model was fitted to any disorder map, the hypotheses, models, hyper-parameters, cross-validation schemes, null models, simulation designs and decision rules were fixed in an analysis plan (dated 28 September 2026; the code archive holds it as plan/preregistration.md, an editorial version in which only descriptive metadata were corrected and which states the SHA-256 digest of the original file; plan/SHA256SUMS.txt, a separate manifest in the same archive, records the SHA-256 digest of each archived plan file). The plan was not deposited in a public registry and is therefore described as pre-specified and not as preregistered. Data retrieval, parcellation alignment, the parity check against Hansen et al., descriptive spatial statistics and a symmetry check of the null models preceded the plan.

The plan specified five hypotheses. H1: random folds (R) give a higher $R^2$cv on signal-free maps than bilateral spatial blocks (SH), with a larger gap for flexible models. H2: for kNN regression and random forests, the homology component, the difference between random folds and homologue-pair folds, exceeds the proximity component, the difference between homologue-pair folds and bilateral spatial blocks. H3a: shuffling under random folds has a false-positive rate above 10%. H3b: the symmetric spin has a false-positive rate of at most 7.5% under every scheme. H4: the conventional spin is more liberal than the symmetric spin under random folds. H5: fewer disorder maps are significant under bilateral spatial blocks with the symmetric spin than under random folds with shuffling. Verdicts under the pre-specified decision rules are given in Supplementary Table 6.

Deviations. For random forests, because of compute limits, the null maps of the ENIGMA analysis were completed only for random folds with shuffling, random folds with the symmetric spin and bilateral spatial blocks with the symmetric spin. The simulation was reduced to 300 maps and to random folds and bilateral spatial blocks with a common shuffling null, and the false-positive rate of the conventional spin was not computed, so H3b and H4 could not be tested for random forests. The final analyses add random forests over five random partitions (Supplementary Fig. 4b). Moran's I, a pre-specified secondary descriptor, is not reported because it was uninformative with dense inverse-distance weights.

Extensions of the plan: inner folds that match the outer scheme; random folds and homologue-pair folds repeated over random partitions (10 for the ENIGMA data, 5 in simulations); within-hemisphere blocks; the aligned spin; the skill score; and a simulation-calibrated correlation length (77 mm).

Additional analyses not specified in the plan: the simulation of tests of map-to-map correlation, its counterpart in the ENIGMA data and a joint null model for the number of significant correlations; the toolbox and fs_LR spins; the distance-dependent split, its homologue-aware variant and a least-squares re-implementation of the published analysis; 500 signal-free maps per condition with 500 null maps per test; a generator with approximate hemispheric correspondence; maps with signal at a correlation length of 77 mm, with ROC analysis, confusion matrices and a replicate $R^2$; formal tests (exact binomial, McNemar, Cochran's Q, Wilcoxon, Friedman–Nemenyi, Holm) and classification against the 2.5–7.5% band; the further performance statistics; the noise and hyper-parameter analyses; random forests over repeated partitions; the effective number of disorder maps; and, after the main analyses, the analyses with one value per homologous pair and the simulations on the 360-region Glasser parcellation.

The in-sample test (least-squares regression on all regions, with $R^2$ tested against null maps) was added last, while the manuscript was being revised, on the signal-free maps, on maps with weaker or no bilateral coupling, on the maps with signal and on the 12 disorder maps. Before it was run we decided that its results would be reported whatever their direction (Supplementary Tables 5a–5c).

Generative null models were added after the initial analyses: BrainSMASH and Moran spectral randomization, each applied to the two hemispheres independently, with a shared seed and, as a remedy, to the sum and the difference of homologous values, plus BrainSMASH on the whole brain. Hypotheses H6a–H6d, the design and the decision rules were written down before the analysis was run (plan/prereg_generative_nulls.md in the code archive); the verdicts are in Supplementary Table 6.

#### Supplementary Note 3

##### Results of the pre-specified analyses

In the pre-specified simulation of signal-free maps (1,000 maps; $\lambda = 50$ mm, $\rho = 0.9$; one partition per scheme; single-region inner folds for ridge regression), shuffling under random folds declared 57% (ridge) and 74% (kNN) of the maps significant, the conventional spin 24% and 27%, and the symmetric spin 7% and 9% (Supplementary Fig. 11). Under bilateral spatial blocks all spins were at or below 5%. Under random folds, the false-positive rates of shuffling rose with bilateral coupling (under bilateral spatial blocks they did not), and under both schemes they rose with correlation length (Supplementary Fig. 12a, b). BrainSMASH surrogates used as target maps reproduced the pattern, with the symmetric spin reaching 8% (kNN, bilateral spatial blocks) (Supplementary Fig. 12c). For maps with signal, bilateral spatial blocks were the most conservative scheme (Supplementary Fig. 13). In the pre-specified analysis of the ENIGMA data, four maps were significant under bilateral spatial blocks with the symmetric spin (AN, MDD, PD and SCZ; $q = 0.035$) (Supplementary Fig. 14); with matched inner folds, none of the 12 passed false-discovery-rate correction (Fig. 5c; Supplementary Table 12c).

Three features of this design were changed in the later analyses: the correlation length, which was calibrated by simulation (Supplementary Fig. 1), the inner folds and the number of random partitions. Single-region inner folds make ridge regression collapse under blocked schemes (Supplementary Fig. 2). A single random partition is not representative: in the pre-specified partition, 24% of regions shared a fold with their homologue, compared with a mean of 9% across 100 random partitions. With five random partitions and the final settings, the conventional spin under random folds declared 33% of the first 500 of these maps predictable with both models (Supplementary Fig. 7), and 39% of the maps of the final simulation at $\lambda = 77$ mm.

Two of the seven predictions of the plan were not supported under the pre-specified decision rules (Supplementary Table 6). The difference between random folds and bilateral spatial blocks was not larger for kNN regression than for ridge regression (H1b). We attribute this to the single-region inner folds of the pre-specified analysis, because with matched inner folds it was larger (0.46 against 0.39). The symmetric spin did not keep the false-positive rate at or below 7.5% under every scheme (H3b): for kNN regression it gave 9% under random folds and under homologue-pair folds.

#### Supplementary Note 4

##### Standard errors of the ENIGMA effect sizes

The released ENIGMA files report uncertainty inconsistently. For some maps the column labelled as the standard error is not the standard error of Cohen's d: for ADHD it is negative and constant, and for OCD and PD it is several times smaller than the standard error implied by the reported P values. We therefore took region-wise standard errors from the reported 95% confidence intervals (width/3.92) when a confidence interval containing d was reported; otherwise from the reported standard errors when their median agreed within 25% with the standard error implied by the reported P values; and otherwise from the reported sample sizes with the large-sample formula $se(d) = \sqrt{((n_1 + n_2)/(n_1 n_2) + d^2/(2(n_1 + n_2)))}$. For every map with P values, the derived standard errors agreed closely with those implied by the P values; the largest discrepancy was for PD (0.036 versus 0.029), where the sample-size formula is slightly conservative (Supplementary Table 14).

### Supplementary Figures

$\lambda$, correlation length; $\rho$, bilateral coupling; s, signal share. Scheme codes are those of Table 3 of the article.

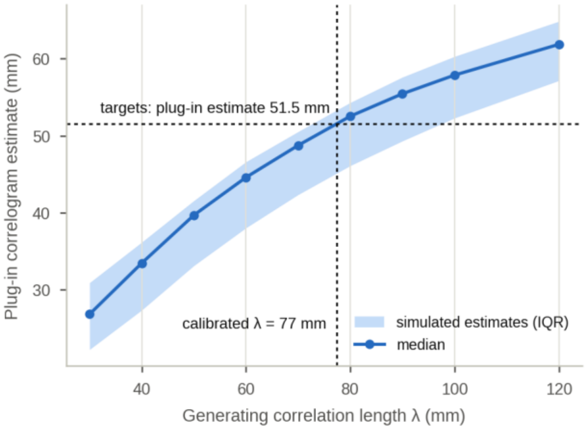


**Supplementary Fig. 1. Calibration of the correlation length.** Gaussian random fields were generated over a grid of correlation lengths $\lambda$, and the plug-in exponential correlogram estimator was applied to each map. Band, interquartile range across simulated maps; line, median. The plug-in estimate of the disorder maps (horizontal line) corresponds to a generating $\lambda$ of about 77 mm (vertical line).

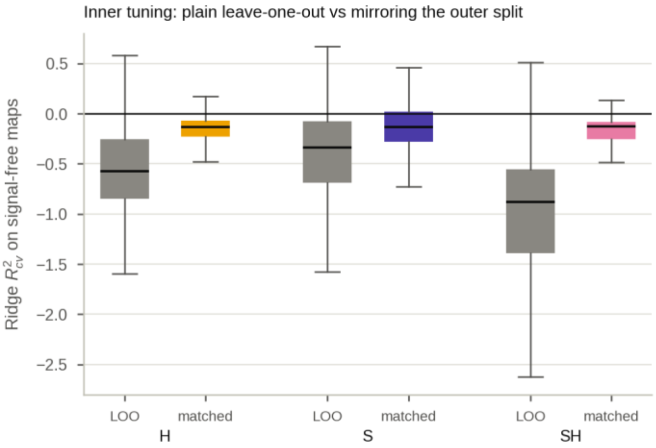


**Supplementary Fig. 2. Inner folds must match the outer folds.** Cross-validated $R^2$ of ridge regression on signal-free maps when the penalty is tuned with single-region inner folds (LOO, grey) or with inner folds of the same kind as the outer folds (matched, coloured), under homologue-pair folds (H), spatial blocks (S) and bilateral spatial blocks (SH). Spatial blocks and bilateral spatial blocks use the same single partition with both kinds of tuning; for homologue-pair folds, the matched box is the mean over the five random partitions used in the simulations, whereas the LOO box comes from the single pre-specified partition. First 200 maps of the pre-specified simulation ($\lambda = 50$ mm, $\rho = 0.9$). Boxes show the quartiles and the median; whiskers extend to the most extreme value within 1.5 interquartile ranges.

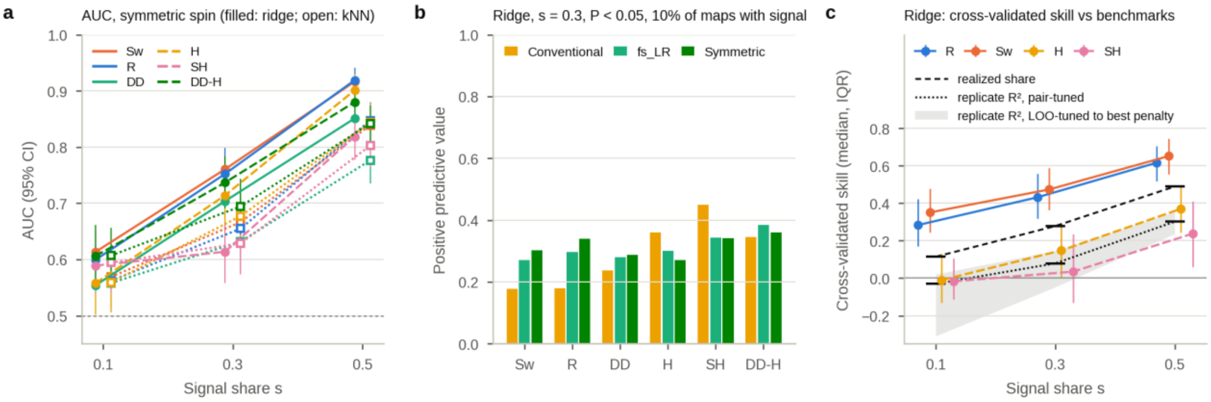


**Supplementary Fig. 3. Maps with signal: discrimination, predictive value and accuracy of the estimate.** Signal-free maps (500) and maps with a signal share s of 0.1, 0.3 or 0.5 (150 each) were generated at $\lambda = 77$ mm and $\rho = 0.9$. **a**, Area under the ROC curve (AUC) of each of the six schemes applied to maps with signal (all except spatial blocks, S) with the symmetric spin (filled circles, ridge; open squares, kNN; bars, 95% bootstrap confidence intervals). **b**, Positive predictive value of a significant result ($P < 0.05$) for ridge regression at $s = 0.3$, if 10% of the tested maps carry a signal. **c**, Cross-validated skill of ridge regression (median and interquartile range) against two benchmarks: the realized signal share (dashed line) and the $R^2$ reached on an independent replicate of the map by a model fitted to the whole map (dotted line, penalty tuned by leave-one-pair-out; band, from leave-one-out tuning to the penalty that is best in hindsight).

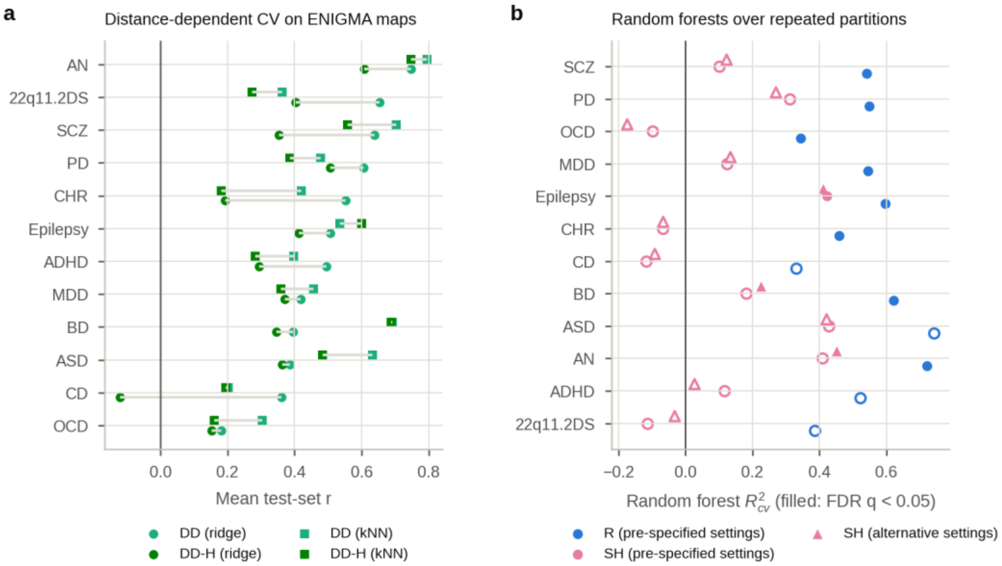


**Supplementary Fig. 4. Distance-dependent schemes and random forests in the ENIGMA data.** **a**, Mean test-set correlation of the distance-dependent split (DD) and its homologue-aware variant (DD-H) for each disorder map. **b**, Random forests over five random partitions (R) and under bilateral spatial blocks (SH), with the pre-specified and an alternative hyper-parameter setting; filled symbols, FDR $q < 0.05$ with the symmetric spin (300, 500 and 500 null maps).

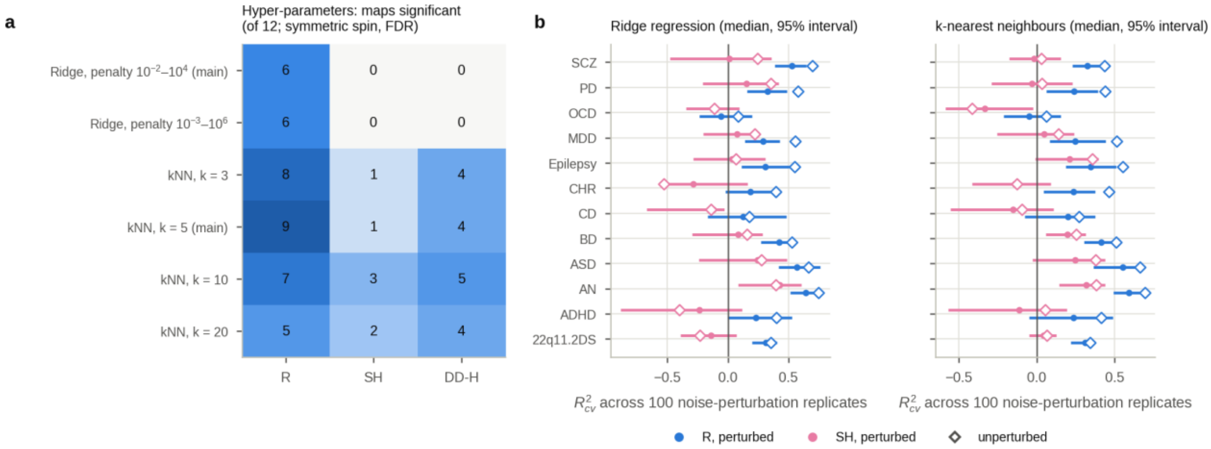


**Supplementary Fig. 5. Robustness of the ENIGMA results.** **a**, Number of disorder maps that are significant (FDR $q < 0.05$, symmetric spin) for alternative hyper-parameters: 5–9 under random folds and 0–5 under the homologue-aware blocked schemes. **b**, $R^2$cv across 100 replicates in which each map was perturbed with noise on the scale of its reported standard errors (median and 95% interval), under random folds (R) and bilateral spatial blocks (SH); open diamonds, unperturbed maps. Bilateral spatial blocks gave fewer significant maps than random folds in 96% of replicates for ridge regression and 99% for kNN regression.

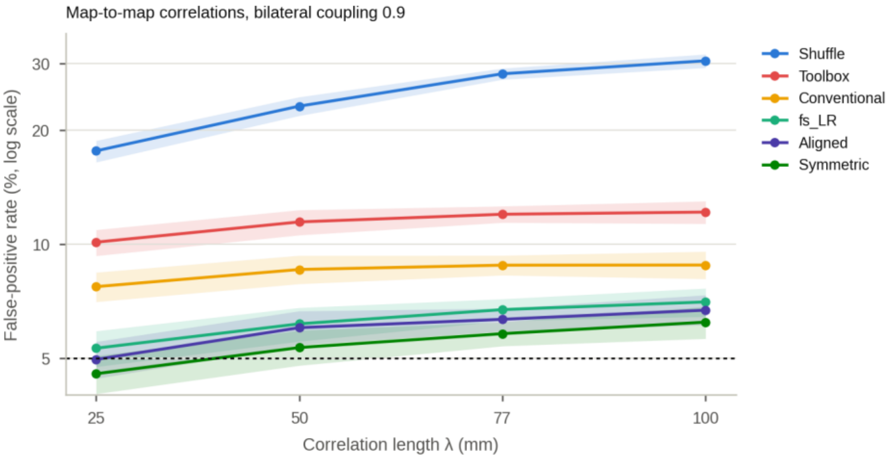


**Supplementary Fig. 6. Tests of map-to-map correlation at other correlation lengths.** False-positive rate of every permutation null model for signal-free maps with correlation lengths of 25 to 100 mm ($\rho = 0.9$; 500 maps per condition and 1,000 at 77 mm; log scale; bands, 95% bootstrap confidence intervals; dashed line, 5%).

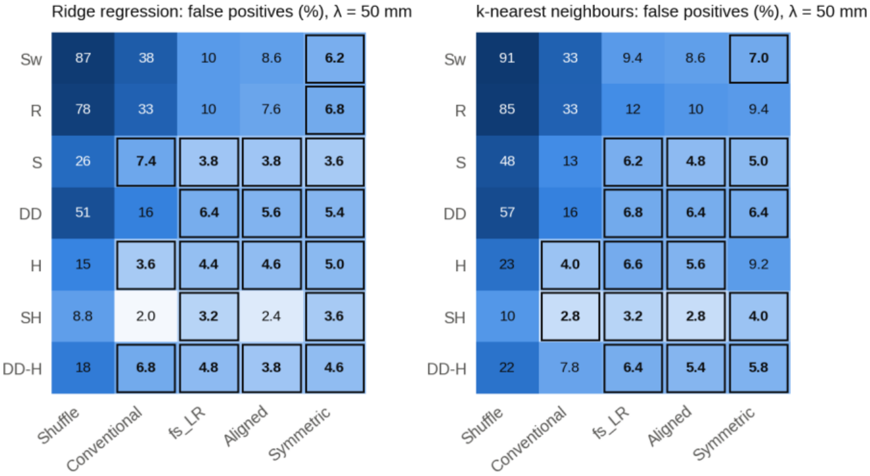


**Supplementary Fig. 7. Cross-validation false-positive rates at a correlation length of 50 mm.** False-positive rates (%) of every combination of cross-validation scheme and null model (first 500 maps of the pre-specified simulation). Outlined cells lie within 2.5–7.5%.

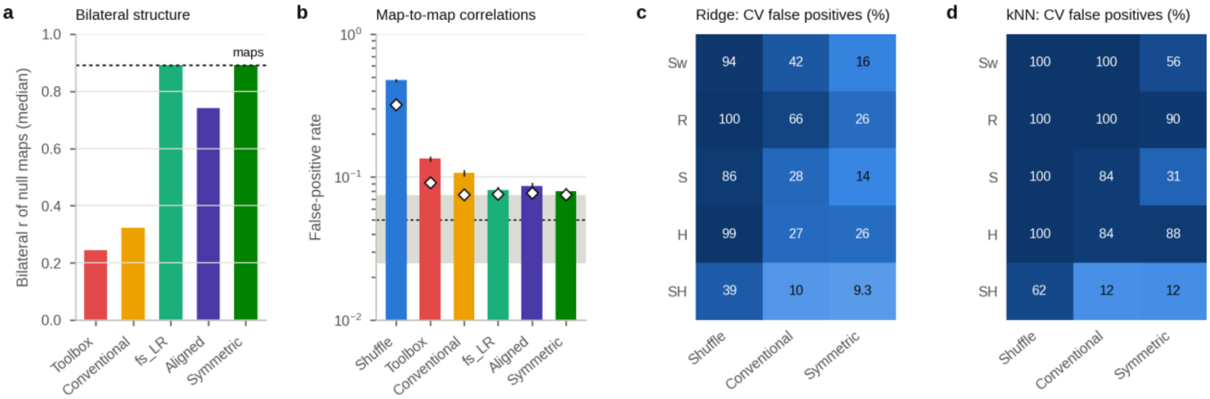


**Supplementary Fig. 8. Glasser parcellation (360 regions, 180 homologous pairs).** Signal-free maps (500) and 28 annotation maps were simulated with the generator of the main analysis ($\lambda = 77$ mm, $\rho = 0.9$) on fsaverage5 geometry. **a**, Bilateral structure of the null maps: median, over the 28 annotation maps, of the median bilateral correlation of their null versions (1,000 null maps; dashed line, the annotation maps themselves). **b**, False-positive rates of tests of map-to-map correlation (bars with 95% bootstrap confidence intervals over maps; grey band, 2.5–7.5%); open diamonds, maps without bilateral coupling ($\rho = 0$). **c**, **d**, Cross-validation false-positive rates (%) of ridge regression (**c**) and kNN regression (**d**) on the first 300 signal-free maps for five schemes (R and H, one random 10-fold partition each; S, SH and Sw, ten blocks) and three null models (500 null maps); no combination lay within 2.5–7.5%.

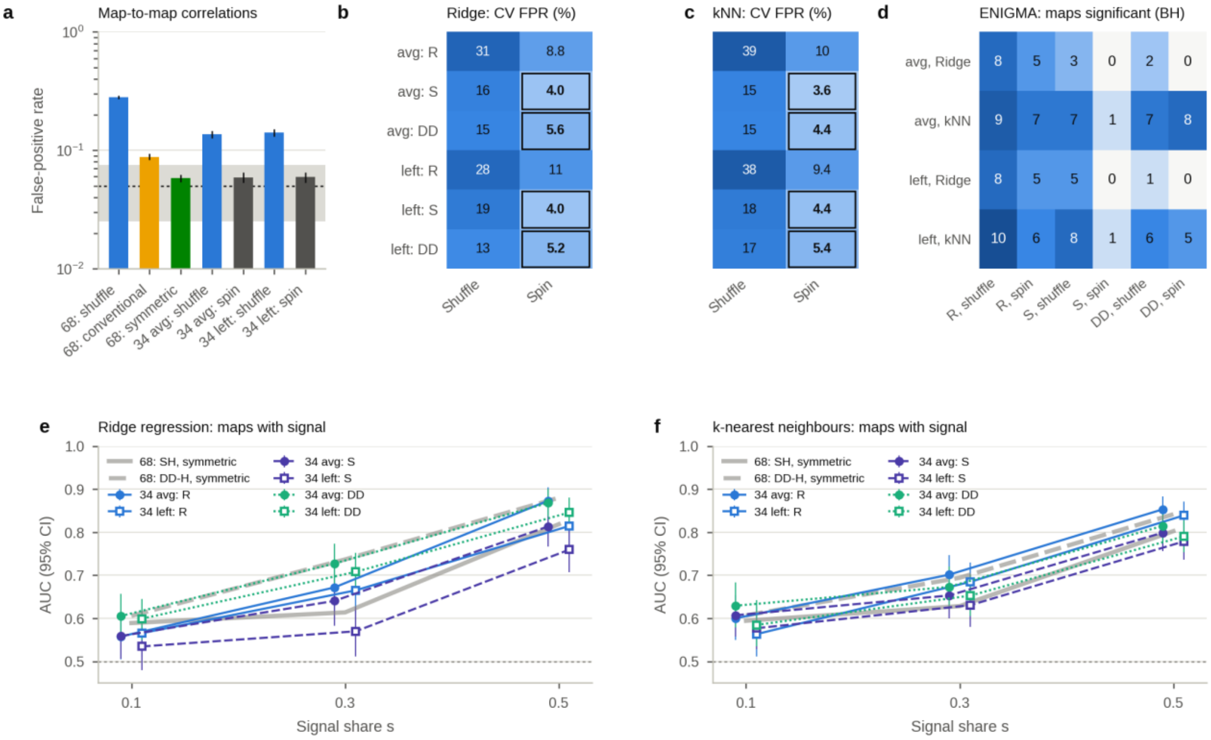


**Supplementary Fig. 9. One value per homologous pair (34 regions).** Every map, targets and annotations alike, was either averaged over the two homologues (homologue average) or restricted to the left hemisphere; the spin rotates the left fsaverage5 sphere (Hungarian re-assignment). **a**, False-positive rates of tests of map-to-map correlation (the first 500 maps of the main simulation, $\lambda = 77$ mm, $\rho = 0.9$, against the 28 annotations; 1,000 null maps), with shuffling and the conventional and symmetric spins on 68 regions for comparison; bars, 95% bootstrap confidence intervals over maps; grey band, 2.5–7.5%. **b**, **c**, Cross-validation false-positive rates (%) of ridge regression (**b**) and kNN regression (**c**) under random folds (R; five partitions), spatial blocks (S) and the distance-dependent split within the hemisphere (DD) on the 500 signal-free maps of the main simulation (500 null maps); outlined cells lie within 2.5–7.5%. **d**, Number of ENIGMA disorder maps predicted significantly (FDR $q < 0.05$, of 12; R over ten partitions; 2,000 null maps). **e**, **f**, AUC for maps with signal (filled symbols, homologue average; open symbols, left hemisphere) and, for comparison, of the two homologue-aware blocked schemes on 68 regions with the symmetric spin (thick lines).

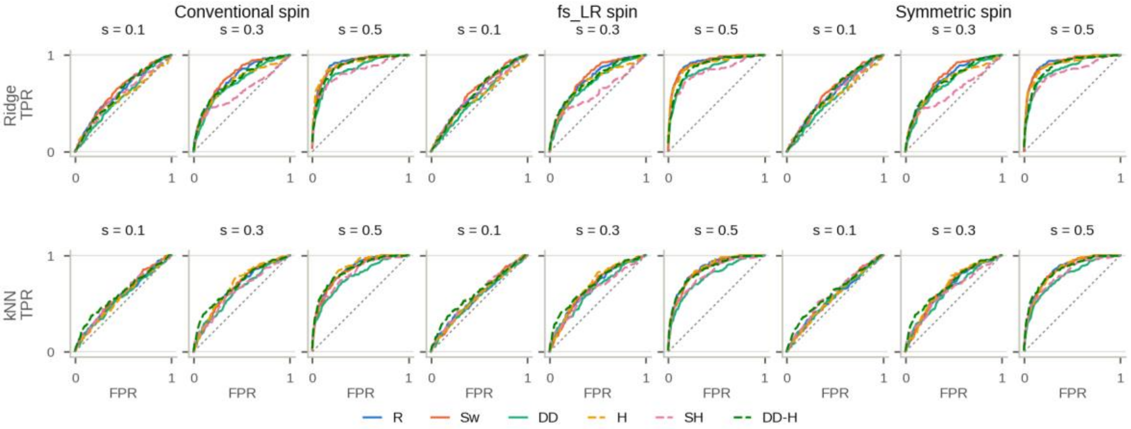


**Supplementary Fig. 10. ROC curves for maps with signal.** ROC curves of the six cross-validation schemes applied to maps with signal (all except spatial blocks, S) for the conventional, fs_LR and symmetric spins at all three signal shares, for ridge regression (top) and kNN regression (bottom).

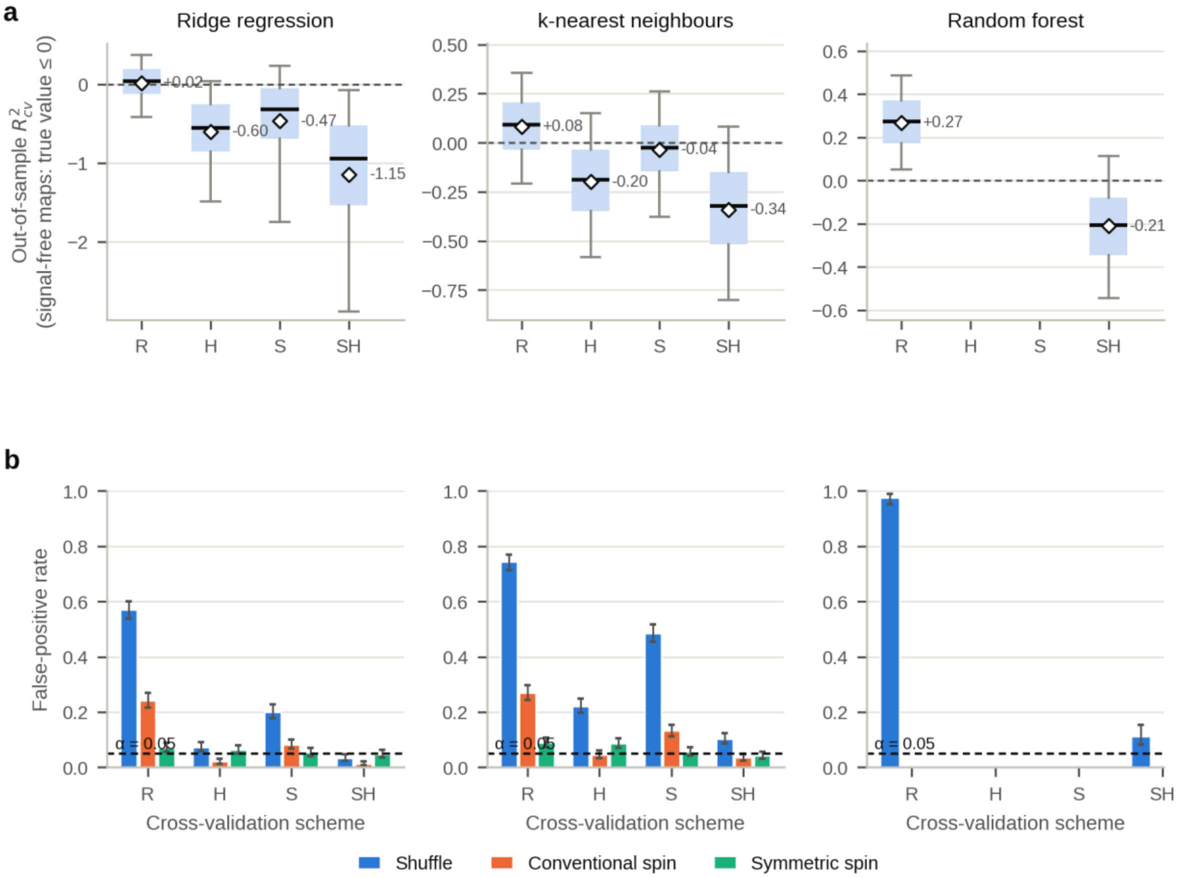


**Supplementary Fig. 11. Pre-specified simulation of signal-free maps.** $\lambda = 50$ mm, $\rho = 0.9$; 1,000 maps; one partition per scheme; single-region inner folds for ridge regression. **a**, Out-of-sample $R^2$cv; boxes, quartiles; line, median; whiskers, 5th–95th percentiles; diamonds and numbers, means. **b**, False-positive rates with 95% Wilson confidence intervals. Random forests: shuffling P values against a common set of 300 shuffled maps.

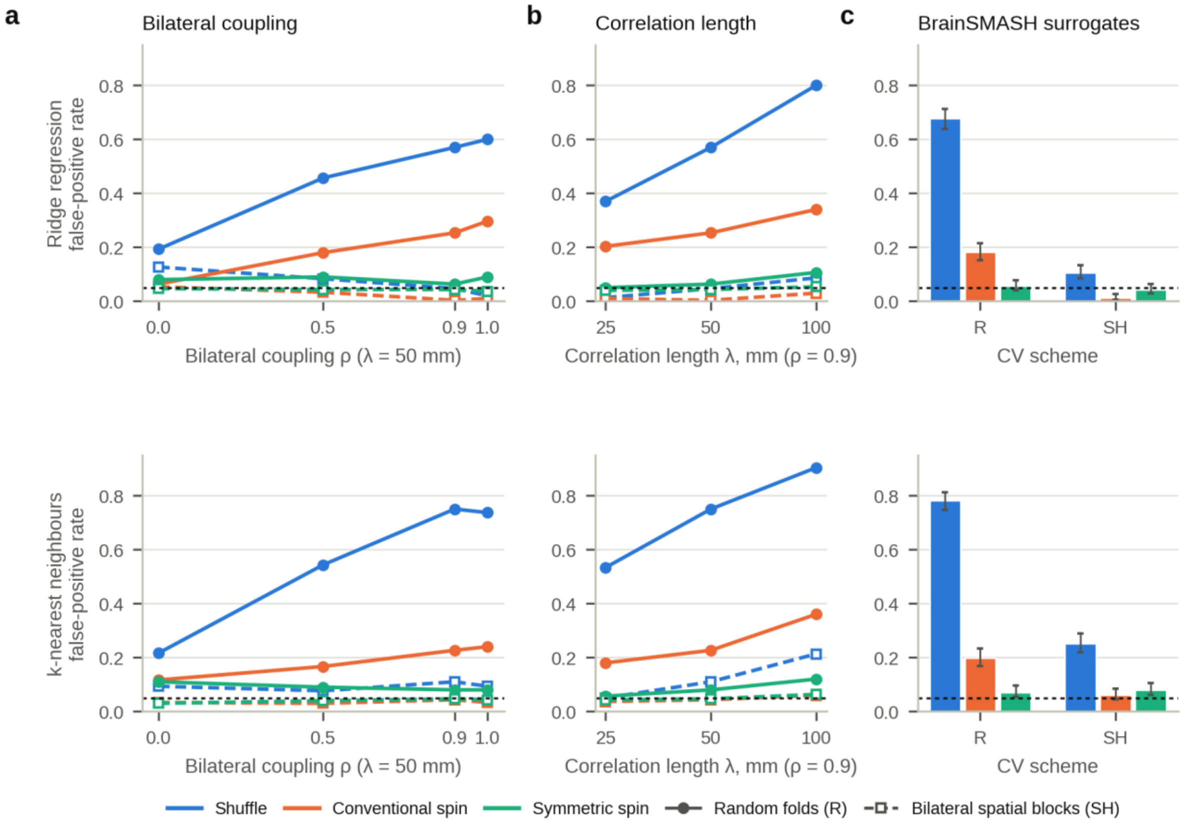


**Supplementary Fig. 12. Pre-specified sensitivity analyses.** False-positive rates as a function of bilateral coupling and correlation length, and with BrainSMASH surrogates as target maps.

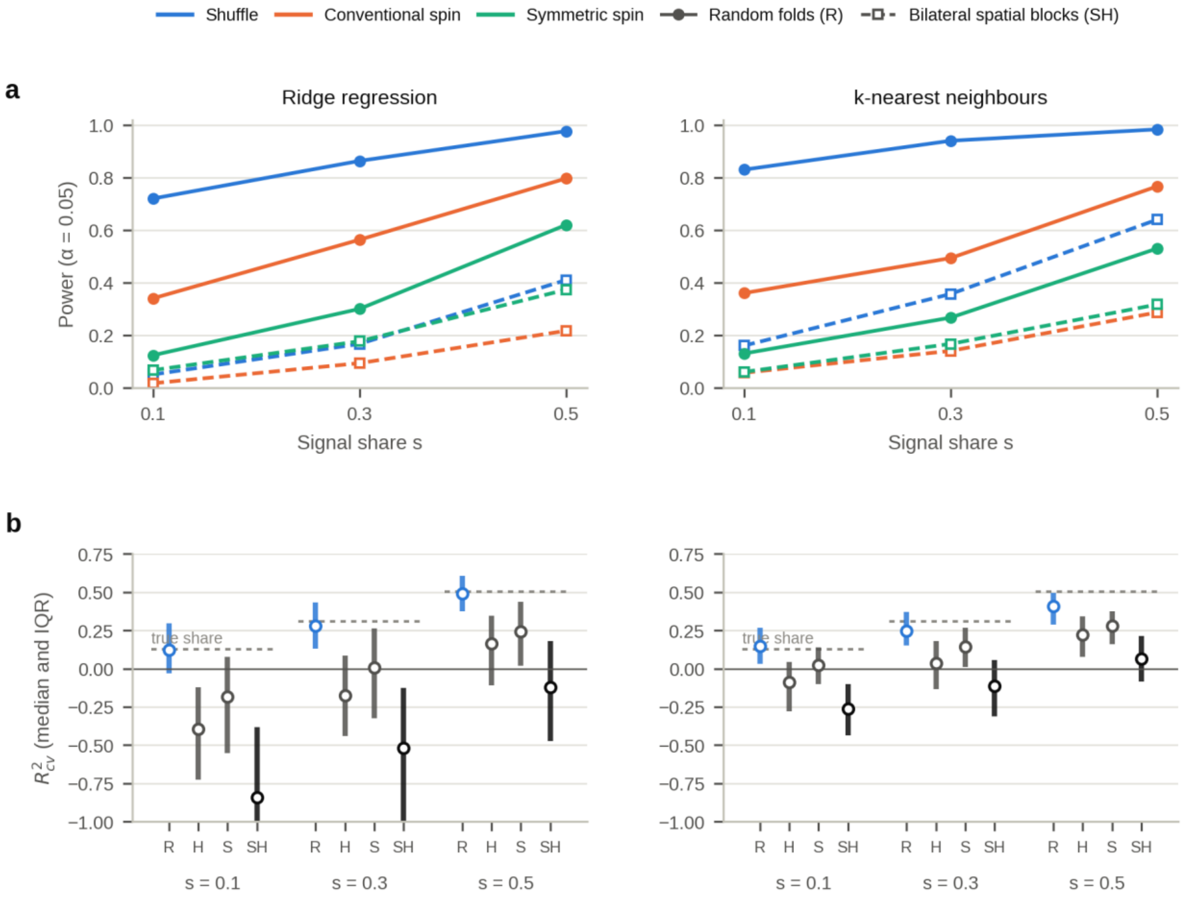


**Supplementary Fig. 13. Pre-specified analysis of maps with signal ($\lambda$ = 50 mm).** Power of each null model and $R^2$cv as a function of the signal share.

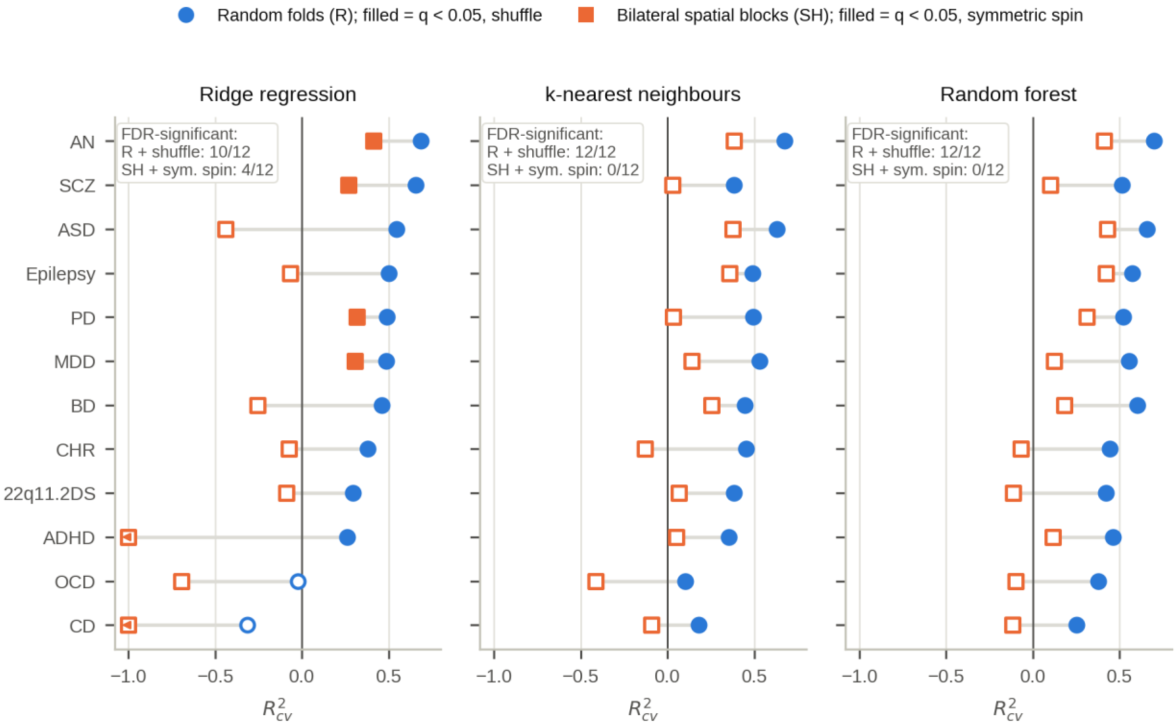


**Supplementary Fig. 14. Pre-specified analysis of the ENIGMA data.** Single-region inner folds for ridge regression; a single partition per scheme.
