## Additional file 3: Supplementary Data 2 (REFORMS and DOME reporting checklists) for "Ignoring hemispheric homology miscalibrates parcel-level null models and cross-validation of brain maps: a simulation study and reanalysis"

### Supplementary Data 2: Reporting checklists (REFORMS and DOME)

Article: Ignoring hemispheric homology miscalibrates parcel-level null models and cross-validation of brain maps: a simulation study and reanalysis

Author: Yavuz Selim İşler

Section numbers refer to the article (1 Background, 2 Methods, 3 Results, 4 Discussion); Supplementary items are in Additional file 1 (Supplementary Information) and Additional file 2 (Supplementary Data 1, Supplementary Tables 1–16).

#### REFORMS checklist (Kapoor et al., Sci Adv 2024)

##### 1. Study goals

| Item | Recommendation | Where and how it is addressed |
| --- | --- | --- |
| 1a | Population or distribution about which the claim is made | Region-level analyses of parcellated human cortical maps that relate one map to others (map-to-map correlations; prediction across regions; in-sample regression tested against null maps). The claims concern testing protocols (cross-validation schemes and null models) applied to bilaterally symmetric maps on the 68-region Desikan–Killiany parcellation, with simulations also on the 360-region Glasser parcellation (Sections 1 and 2.1; Table 1). |
| 1b | Motivation for this population | Such analyses are widely used, and ENIGMA summary statistics are released at the Desikan–Killiany level; the maps are strongly bilaterally symmetric (median bilateral correlation 0.91; Section 3.1; Fig. 1a). |
| 1c | Motivation for using ML | Multivariate regression across regions is used in published studies (e.g. Hansen et al., Nat Neurosci 2022, who fitted least squares, reported the test-set correlations of a distance-dependent split descriptively and tested the in-sample fit with spin tests). The study evaluates how such models are validated and tested; it does not propose a new predictor. Ridge regression (a regularized linear model) and kNN regression (a non-linear model) are the test cases for cross-validation, and least squares is used for the in-sample test and for the re-implementation of the published analysis (Sections 1 and 2.6; Supplementary Methods). |

##### 2. Computational reproducibility

| Item | Recommendation | Where and how it is addressed |
| --- | --- | --- |
| 2a | Dataset used, with link or DOI | Public data: ENIGMA Toolbox (commit b08974b) and the receptor atlas of Hansen et al. (commit f8b41da); provenance and SHA-256 checksums in data/raw of the archive (Declarations, Availability of data and materials; https://doi.org/10.5281/zenodo.24450245). |
| 2b | Code used, with link or DOI of the version | All analysis code under the MIT licence, with pinned package versions (https://github.com/winterdrops/hemispheric-homology-brain-maps, release v1.1.1; https://doi.org/10.5281/zenodo.24450245). |
| 2c | Computing infrastructure | Python 3.11 with the versions listed in the Supplementary Methods and pinned in Codes/requirements.txt; single-threaded linear algebra; Linux and Windows; a full rerun takes about 8 hours with 4 parallel workers (Section 2.10; Supplementary Methods, Software and reproducibility; README.md and Codes/README.md of the archive). |
| 2d | README with instructions | README.md and Codes/README.md describe installation and running, and map every figure and table to the step that computes it and the result file it reads. |
| 2e | Reproduction script for all results | Codes/run_all.py reruns every analysis from the raw data and regenerates the result files, figures and supplementary tables; Codes/check.py runs unit tests and recomputes a subset for comparison with the archived results (Section 2.10; Codes/README.md). |

##### 3. Data quality

| Item | Recommendation | Where and how it is addressed |
| --- | --- | --- |
| 3a | Data sources, collection, | Targets: 12 ENIGMA case–control Cohen's d maps of cortical thickness from |

| Item | Recommendation | Where and how it is addressed |
|---|---|---|
| | ground truth and documentation | consortium analyses (Section 2.2; Supplementary Table 1). Predictors: 19 PET receptor and transporter maps, 6 MEG power maps, 2 connectome-degree maps from the Human Connectome Project and Mesulam's laminar-differentiation classes, all from cohorts independent of the targets. In simulations the ground truth is known by construction (Section 2.4). |
| 3b | Sampling frame | Samples are the cortical regions (68 Desikan–Killiany regions; 360 Glasser regions in simulations); each map is one dataset. Target maps are group-level effect sizes from the consortia's participants. |
| 3c | Why the data are useful for the task | The ENIGMA maps are standard targets in published region-level analyses; simulated signal-free maps and maps with a known signal provide the truth needed for false-positive rates and power. |
| 3d | Outcome variable, definition and descriptive statistics | Region-wise Cohen's d of cortical thickness (cases versus controls); range and bilateral correlation of each map in Supplementary Table 1 and Fig. 1a. Simulated targets are standardized Gaussian random fields (Section 2.4). |
| 3e | Sample size and outcome frequencies | 68 regions per map, 12 real maps; 150–2,000 simulated maps per condition (500 signal-free maps and 150 maps with signal per signal share in the main simulations; 2,000 maps per bilateral coupling for the in-sample test; Sections 2.4 and 2.7; Table 1; Supplementary Methods). The outcome is continuous. |
| 3f | Missing data | None: all regions are available for every target and predictor map. |
| 3g | Representativeness for the claim | Simulations are calibrated to the data (correlation length 77 mm, bilateral coupling 0.9; Supplementary Fig. 1) and repeated under alternative conditions: correlation length, bilateral coupling, approximate hemispheric correspondence, generative null models, one value per homologous pair and a finer parcellation (Sections 2.7, 3.2–3.6). |

#### 4. Data preprocessing

| Item | Recommendation | Where and how it is addressed |
|---|---|---|
| 4a | Excluded samples and rationale | No regions were excluded. A fixed rule chose one map per condition; schizotypy (not a case–control contrast) and nested epilepsy subtypes were excluded (Section 2.2; Supplementary Methods). |
| 4b | Impossible or corrupt samples | None were found. Where released standard-error columns were inconsistent with the reported P values, standard errors were taken from confidence intervals or sample sizes (Supplementary Note 4; Supplementary Table 14). |
| 4c | Transformations from raw data to model input | Receptor maps were mapped from the Lausanne scale-33 parcellation to Desikan–Killiany regions by name; predictors were standardized with training-set statistics inside every training set; no imputation (Section 2.2; Supplementary Methods). |

#### 5. Modeling

| Item | Recommendation | Where and how it is addressed |
|---|---|---|
| 5a | All models trained | Ridge regression (unpenalized intercept; 25 penalties between $10^{-2}$ and $10^4$), kNN regression ($k = 5$) and random forests (100 trees); ordinary least squares for the re-implementation of the published distance-dependent analysis and for the in-sample test on 28 annotations and on 19 receptor maps (Sections 2.6 and 2.8; Table 4; Supplementary Methods). |
| 5b | Justification of model types | Least squares as in the published analysis; ridge regression as a regularized linear model and kNN regression as a non-linear model; random forests represent flexible models (Sections 1, 2.6 and 2.8; Supplementary Note 2). |
| 5c | Evaluation method, splits and folds | Seven cross-validation schemes (Table 3; Fig. 3a; Section 2.6); random folds and homologue-pair folds averaged over random partitions; for every null map the complete pipeline, including tuning, was repeated (Section 2.5). |
| 5d | Selection of the reported models | No selection between model types; all pre-specified models are reported (Section 2.9; Supplementary Notes 2 and 3; Supplementary Table 6). |
| 5e | Hyper-parameter tuning | The ridge penalty was tuned inside every training set with inner folds of the same kind as the outer folds (the distance-dependent split: single regions; its homologue-aware variant: homologous pairs; neither spatially blocked); k was fixed; sensitivity to a wider grid and to other k is reported (Section 2.6; Supplementary Fig. 2; Supplementary Fig. 5a; Supplementary Table 13a). |
| 5f | Appropriate baselines | Signal-free maps, permutation and spin null models, the same-fold training-mean predictor (skill score) and a replicate $R^2$ benchmark for maps with signal (Sections 2.5 and 2.7; Supplementary Methods; Supplementary Fig. 3). |

#### 6. Data leakage

| Item | Recommendation | Where and how it is addressed |
| --- | --- | --- |
| 6a | Preprocessing and modelling use training data only | Feature standardization and penalty selection happen inside training sets; the pipeline is repeated for every null map (Sections 2.5 and 2.6; Supplementary Methods). |
| 6b | Dependencies or duplicates between training and test sets | This is the subject of the study. Homologous regions are near-duplicates and neighbours are dependent; homologue-aware schemes keep pairs on one side of every split, spatial blocks separate neighbours, and homologue leakage is reported for every scheme (Table 3; Fig. 3a; Sections 3.3 and 3.4). |
| 6c | Legitimacy of each feature | Predictors are normative maps from independent cohorts; no feature is derived from the targets (Section 2.2). |

#### 7. Metrics and uncertainty

| Item | Recommendation | Where and how it is addressed |
| --- | --- | --- |
| 7a | Metrics used and their suitability | $R^2$cv from pooled out-of-fold predictions; mean test-set correlation for the distance-dependent schemes; $R^2$ of the in-sample fit; for testing protocols, false-positive rates, power at a matched error rate, AUC, sensitivity, specificity, predictive values and MCC (Sections 2.6 and 2.7; Supplementary Methods). |
| 7b | Uncertainty estimates | Wilson and map-level bootstrap confidence intervals, Monte Carlo standard errors, stratified bootstrap intervals for AUC, variation over partitions and noise perturbation (Section 2.7; Supplementary Data 1). |
| 7c | Statistical tests and their assumptions | Monte Carlo permutation P values; exact binomial, McNemar and Cochran's Q tests; one-sample t-tests on per-map rejection proportions; Wilcoxon signed-rank tests with Hodges–Lehmann estimates; Friedman tests with Nemenyi comparisons; paired bootstrap tests of AUC differences; Benjamini–Hochberg and Holm correction. Exact tests were used for discrete rejection counts. Because the 28 tests on one map are dependent, tests of map-to-map correlation used the map as the unit (map-level bootstrap intervals, and t-tests and Wilcoxon tests on per-map rejection proportions). Protocols and schemes applied to the same maps were compared with paired tests (Sections 2.5, 2.7 and 2.8; Supplementary Methods). |

#### 8. Generalizability and limitations

| Item | Recommendation | Where and how it is addressed |
| --- | --- | --- |
| 8a | Evidence of external validity | Findings were repeated across correlation lengths and bilateral coupling, with approximate hemispheric correspondence, with generative null models, with one value per homologous pair and on the Glasser parcellation (Sections 3.2–3.6; Supplementary Figs 6–9). |
| 8b | Contexts in which the findings may not hold | Non-stationary or anisotropic autocorrelation, vertex-level spins, spins that allow a value to be used more than once, volumetric parcellations, maps without bilateral symmetry and real data at finer resolutions (Section 4, scope and limitations). |

### DOME recommendations (Walsh et al., Nat Methods 2021)

#### Data

| Aspect | Response |
| --- | --- |
| Provenance | Public ENIGMA summary statistics (12 maps) and 28 normative annotation maps; simulated signal-free maps and maps with a known signal (1,000 signal-free maps for the map-to-map tests; 500 signal-free maps and 150 maps per signal share for prediction; 2,000 maps per coupling for the in-sample test). |
| Dataset splits | Regions are split by seven cross-validation schemes (Section 2.6; Table 3). Whether training and test sets are independent is the subject of the study. |
| Redundancy between data splits | Homologous regions are near-duplicates; the share of test regions whose homologue is in the training set is reported for every scheme (91% for random folds, 0% for bilateral spatial blocks; Table 3). |
| Availability of data | All inputs are public; derived data and results are archived with a DOI |

| Aspect | Response |
| --- | --- |
| | (https://doi.org/10.5281/zenodo.24450245; receptor-derived data and results under CC BY-NC-SA 4.0). |

#### Optimization

| Aspect | Response |
| --- | --- |
| Algorithm | Ridge regression, kNN regression, random forests and ordinary least squares; established algorithms (scikit-learn or closed-form implementations; the closed-form ridge and kNN predictions are checked against scikit-learn in Codes/check.py). |
| Meta-predictions | No. |
| Data encoding | Continuous region-level values; predictors standardized with training-set statistics. |
| Parameters | Ridge: 28 coefficients, an intercept and one penalty; kNN: $k = 5$; random forests: 100 trees, one third of the features per split, minimum leaf size 3. |
| Features | 28 predictors (19 receptor maps in a secondary analysis); no feature selection. |
| Fitting | With about 61 training regions per fold and 28 predictors, ridge regression is regularized by a penalty tuned in nested cross-validation; overfitting is assessed on signal-free maps and against a replicate $R^2$ benchmark. |
| Regularization | Ridge penalty (25 values, nested tuning); kNN with $k = 5$; random forests with a minimum leaf size. |
| Availability of configuration | All hyper-parameters are given in Section 2.6, the Supplementary Methods and the code (MIT licence). |

#### Model

| Aspect | Response |
| --- | --- |
| Interpretability | Not the aim: the models serve to evaluate validation and testing protocols. |
| Output | Regression. |
| Execution time | Seconds per map and null model on a laptop; the complete study about 8 hours with 4 parallel workers. |
| Availability of software | Analysis code and the hemisafe package (MIT) with a pinned environment (https://github.com/winterdrops/hemispheric-homology-brain-maps, release v1.1.1; https://doi.org/10.5281/zenodo.24450245). |

#### Evaluation

| Aspect | Response |
| --- | --- |
| Evaluation method | Cross-validation under seven schemes; in-sample regression tested against null maps; permutation, spin and generative null models; simulations with known truth; reanalysis of the ENIGMA maps. |
| Performance measures | $R^2$cv and mean test-set correlation; false-positive rates, power, AUC and predictive values of testing protocols. |
| Comparison | All schemes and null models are compared on the same maps; the published distance-dependent analysis was re-implemented; training-mean baseline. |
| Confidence | Confidence intervals for every false-positive rate and AUC; formal tests with multiple-testing correction (Section 2.7; Supplementary Methods). |
| Availability of evaluation | All result files, Supplementary Data 1 (Supplementary Tables 1–16) and the Source Data are archived (https://doi.org/10.5281/zenodo.24450245). |
